# Genetic code refactoring enables selective genetic communication in the gut microbiome

**DOI:** 10.64898/2026.12.19.775473

**Authors:** Dhriti K. Rao, Noe Rodriguez-Rodriguez, Wesley E. Robertson

## Abstract

The gut microbiome is composed of hundreds of species, with this dynamic community sharing genetic material across distinct taxa. Enabled by the universality of the genetic code, horizontal gene transfer is critical for long-term bacterial evolution but detrimental for *in situ* investigation of the microbiome, compromising the efficacy and biosecurity of biotherapeutics. Synthetic bacteria with reprogrammed genetic codes provide a route toward controlling gene transfer but were limited to plasmid-based systems *in vitro*. Here, we evolve a recoded *E. coli* strain, Syn61, to increase survival in competitive conditions. We refactor the genetic code throughout the genome, enabling the antibiotic-free maintenance of orthogonality within complex microbial communities. This reinforces biocontainment, preventing the leakage of synthetic genes into environmental organisms. In the mouse gut, we selectively transfer a refactored gene to a target synthetic strain, therefore demonstrating selective genetic communication as a new-to-nature property in a real-world environment.

## Introduction

Composed of hundreds to thousands of species, the gut microbiome plays a significant role in human health and disease^1^. Within this highly complex community, traditional species boundaries can blur due to bacteria from distinct species, or even distinct phyla, exchanging dozens to hundreds of genes per year by horizontal gene transfer (HGT)^2^. While critical for bacterial evolution and species survival over long time periods, the dynamic nature of HGT renders *in situ* investigation and manipulation of the microbiome challenging. Current approaches to interrogate the microbiome introduce modified bacteria or use sequence-programmed recombination to install synthetic DNA in the genomes of specific resident gut bacteria^3,4^. However, both strategies suffer from a lack of genetic stability: HGT can destabilise engineered pathways and leak synthetic modules into native species, thus compromising intended function and biosecurity^5^. Notably, recent clinical trials using engineered microbes failed due to HGT, causing both escape from strain biocontainment as well as widespread dissemination of an introduced gene circuit into the native gut microbiome^5^.

Horizontal gene transfer is enabled by the near-universal nature of the genetic code, which allows genes from one species to be faithfully translated in others^6^. The canonical genetic code contains a high degree of redundancy, utilising sixty-four codons to encode the twenty canonical amino acids, as well as stop signals for protein synthesis. With advances in total genome synthesis, it is possible to comprehensively redesign bacterial genomes, enabling reprogramming of the genetic code to test the essentiality of this redundancy^7^. Two recoded *E. coli* strains, Syn61 and Syn57, have been generated through the synthesis of genomes where all annotated instances of specific target codons are replaced by synonyms, thus compressing the genetic code^8,9^. In Syn61, the tRNAs and release factors responsible for decoding the target codons were then deleted to generate Syn61Δ3, an *E. coli* strain which is incapable of decoding the TCG, TCA and TAG codons^10^. Through the introduction of anticodon-swapped tRNAs, these liberated codons can then be reassigned to alternative canonical amino acids^11,12^. This fundamental restructuring - or refactoring - of the genetic code results in bidirectional isolation at the gene level, as genes written in the orthogonal code are incorrectly decoded in wild-type (WT) cells and vice versa. This method for turning off genetic communication is a promising strategy for blocking HGT in controlled *in vitro* conditions^11-13^. However, past approaches were precluded from use in complex environments due to (i) limited fitness for survival in harsh conditions, (ii) dependence on antibiotic selection pressure to maintain, or ‘lock’, orthogonal genetic codes, and (iii) use of plasmids to carry refactored genes, as these may be lost and moreover do not prevent the dissemination of genes not harboured on that refactored plasmid (i.e. any gene on the genome is still liable to spread).

Here, we evolve Syn61 to augment its survival in resource-limiting conditions, allowing us to investigate hypotheses about refactored genetic codes within complex communities. We show that refactoring the genetic code of essential genes enables antibiotic-free locking of orthogonal genetic codes, with refactoring throughout the genome thus extending biocontainment to genomic sequences. Furthermore, we show how this ensures resistance to mobile genetic elements as well as prevents the leakage of synthetic genes – whether episomal or genomic - into environmental organisms. By deploying this strain into microbiome communities, both *in vitro* and in the mouse gut, we selectively transfer a gene to a target synthetic strain within a mixed population, therefore turning on selective genetic communication. This research advances genetic code engineering from proof-of-principle experiments in the laboratory to demonstrations of new-to-nature properties with enhanced biosecurity in complex, real-world environments.

## Results

### Generation of a fitness-improved Syn61 strain with minimal mutations

Syn61 contains >18,000 synonymous codon changes and a significant growth defect relative to MDS42^14^, its parental WT *E. coli* strain (**Fig. 1a**). Synonymous changes to individual coding sequences are known to impact gene expression levels^15,16^, protein folding^17^, and overall cell viability^18^. Previously, the growth rate of Syn61 was increased using an MP6-based random mutagenesis approach for continuous evolution^19^. After five rounds of MP6 mutagenesis and selection for growth – two before tRNA and release factor 1 (RF1) deletion, and three after – the strain contained 485 mutations^10^. While this led to significant gains in growth rate in rich media in the laboratory, mutation effects are environment-specific, and a random approach to mutagenesis risks the accumulation of collateral mutations that may have a deleterious impact in physiological and competitive environments, such as the gut.

**Fig. 1.**
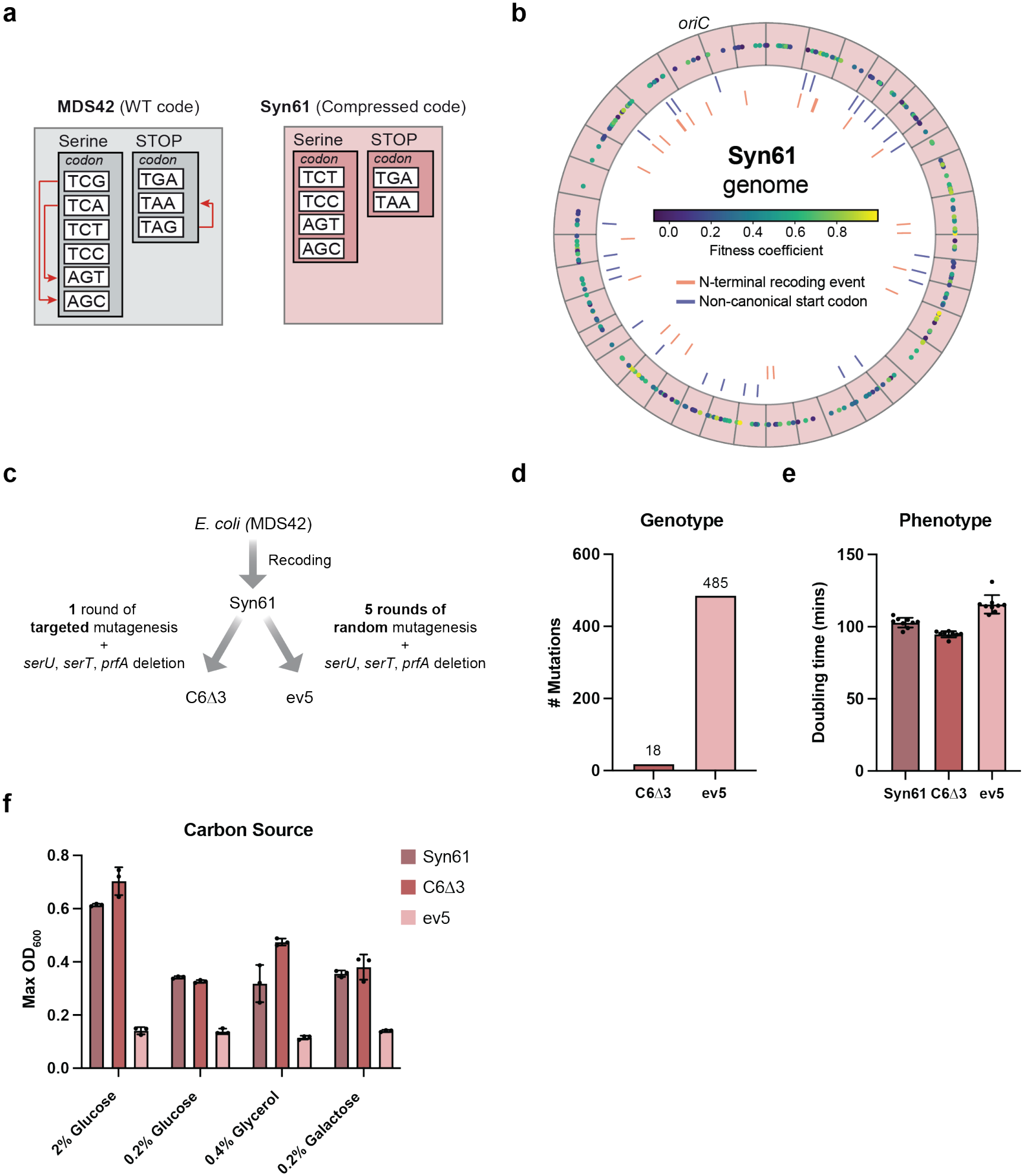
Targeted mutagenesis enables evolution of a more resilient recoded *E. coli* strain. **(a)** Wild-type (WT) and compressed *E. coli* genetic codes. The grey box depicts serine and stop codons in the WT genetic code. Target codons were systematically replaced by specific synonyms (red arrows) to create a compressed genetic code in Syn61 (pink box). **(b)** Map of the MDS42 *E. coli* genome (grey wheel). The second wheel indicates the positions of essential genes, coloured by their fitness coefficient (yellow = highly correlated to fitness), based on CRISPRi data from Hawkins *et al*. (*19*). The inner wheels mark positions of essential genes with either a recoded TCR codon in the first 8 codons (in orange) or a non-canonical (GTG/TTG) start codon (in purple). **(c)** Comparison of targeted evolution strain C6Δ3 with random evolution strain Syn61Δ3(ev5). Syn61 was generated by total synthesis of a genome designed using MDS42 as a template, with synonymous codon compression as described in panel (A). We generated C6 from Syn61 through one round of targeted mutagenesis followed by deletion of tRNA^Ser^_CGA_ (*serU*), tRNA^Ser^_UGA_ (*serT*) and release factor 1 (*prfA*), which yielded C6Δ3. Syn61Δ3(ev5) was derived previously through five rounds of random mutagenesis as well as the aforementioned deletions (*9*). ‘ev5’ is Syn61Δ3(ev5). **(d)** Number of mutations in C6Δ3 and ev5 relative to Syn61. Both contain 3 targeted deletions (of *serU, serT*, and *prfA*), with an additional 15 point mutations in C6Δ3 and 482 point mutations, indels and rearrangements in ev5. **(e)** Doubling times of Syn61, C6Δ3, ev5 in 2xYT liquid media. Doubling times were calculated on the basis of growth curves measured for n = 9 replicate cultures for each strain. **(f)** Growth of Syn61, C6Δ3, and ev5 on minimal media supplemented with different carbon sources. Strains were grown under each condition for 48 hours and the maximum OD_600_ reached during this period was recorded (n=3 cultures per strain).

In a targeted approach, we chose to focus mutagenesis on regions expected to be linked to cell fitness. To compile a list of target genes, we analysed data from a CRISPRi screen by Hawkins *et al*., which quantified the fitness impacts of knocking down expression of essential genes to different extents in *E. coli*^20^. Based on this data, we calculated a ‘fitness coefficient’ for each gene in the screen (**Fig. 1b, Supplementary Table 1**) and identified genes that were in the top quartile of this metric. Within the subset of genes whose expression levels are tightly linked to fitness, we then identified genes which harboured recoding events and/or non-canonical start codons within their N-terminal coding sequence (NCS). We hypothesised that these genes would be dysregulated in Syn61 due to synthetic design changes – these criteria yielded eight genes to target for mutagenesis (**Supplementary Table 1**).

Altering codon usage in the NCS of fitness-limiting genes in semisynthetic recoded strains has been shown to overcome growth defects^9^. For the 8 target genes, we therefore electroporated synonymous NCS libraries into Syn61 cells expressing the recombinase CspRecT^21^, followed by passaging to enrich for strains with beneficial edits. This enabled evolution of a strain, C6, with an improved growth rate and just fifteen point mutations, concentrated at the N-termini of the target genes *dnaA* and *rpsM* (**Extended Data Fig. 1a, b, Supplementary Table 1**). We then deleted *serU, serT* and *prfA* (encoding tRNA^Ser^_CGA_, tRNA^Ser^_UGA_ and RF1) to generate the strain C6Δ3. While tRNA and release factor deletion in previously evolved Syn61 strains was accompanied by 52 mutations and a 1.7-fold reduction in growth rate, C6Δ3 showed no significant growth defect compared to C6 (**Extended Data Fig. 1c, d**) and picked up just two mutations during the deletion process. In rich media, C6Δ3 grew comparably to a strain previously generated through five rounds of random mutagenesis, which harbours 27x more mutations (**Fig. 1c-e**). Notably, when compared to this previously evolved strain of Syn61, C6Δ3 showed improved growth on minimal media supplemented with a range of carbon sources whose utilisation has been linked to improved gut colonisation^22^ (**Fig. 1f**).

### Refactoring the genetic code on genomically-encoded essential genes enables antibiotic-free genetic isolation

With three open codons, it has previously been shown that reassignment to other canonical amino acids refactors the genetic code and enables genetic isolation in Syn61-derived strains^11,12^. For cells to stably maintain an orthogonal code over time, an essential gene must be dependent on it (**Fig. 2a**). This code locking has previously been achieved through the refactoring of plasmid-encoded antibiotic resistance genes, which are rendered conditionally essential through continuous supplementation of the corresponding antibiotic^11^. We hypothesized that refactoring constitutively essential genes, harboured on the genome, would enable antibiotic-free genetic isolation. Furthermore, as opposed to plasmids which may be lost, genomic integration is expected to additionally stabilize code-locking.

**Fig. 2.**
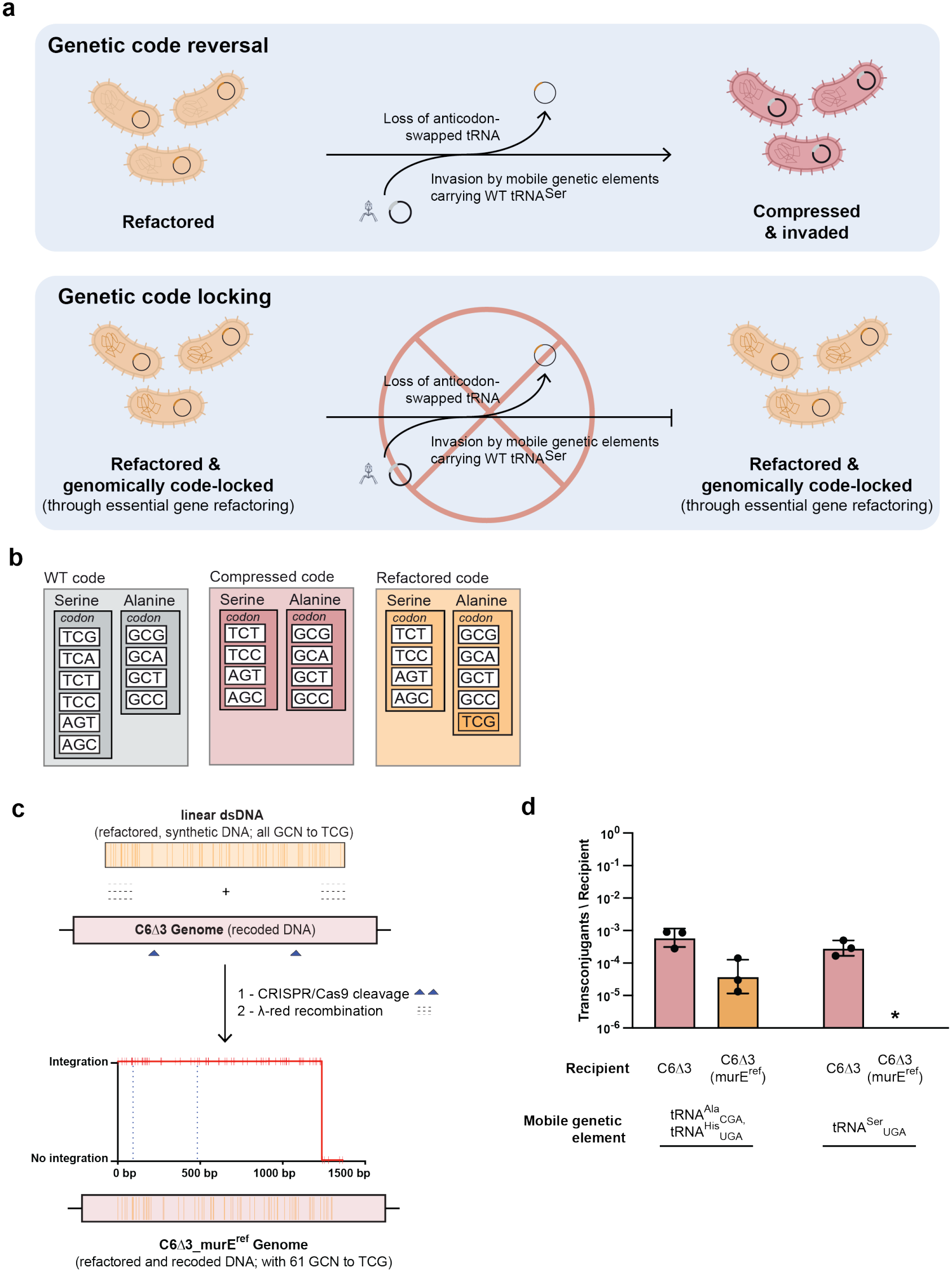
Codon reassignment in essential genes on the genome enables antibiotic-free genetic isolation. **(a)** Genetic code locking schematic. Refactored cells (displayed in orange) contain engineered tRNAs which reassign the open codons of Syn61-derived strains to alternative amino acids. Over time, cells may lose these engineered tRNAs due to random drift or competition with incoming mobile genetic elements containing wild-type (WT) tRNAs, leading to reversion of the genetic code to a compressed form (represented in pink) and invasion. Cells that are not only refactored but also code-locked through the refactoring of essential genes are resistant to this, as their survival is dependent on maintenance of the orthogonal genetic code. **(b)** Schematic of compressed and refactored codes. Introduction of an engineered tRNA^Ala^_CGA_ directs incorporation of alanine at TCG codons (which are decoded as serine in the WT code, and have no meaning in a compressed code). **(c)** Integration of refactored codons in *murE*, an essential gene for cell wall biosynthesis. Linear double-stranded (ds) synthetic DNA harbouring refactored GCN to TCG codons (orange box, with vertical orange lines indicating the position of TCG codons) was electroporated into C6Δ3, alongside a plasmid expressing a gRNA targeting cleavage on the genome (blue triangles). Following induction of Cas9 and lambda red expression, integration of synthetic DNA modifies the protospacer adjacent motif (PAMs) on the genome. The vertical blue dotted lines represent the positions of PAM sites, and the red line indicates the presence/absence of refactored codons at a given position in the most refactored clone, C6Δ3_murE^ref^. **(d)** Resistance to import of *serT*-containing plasmids in a genomically code-locked strain. Donor strains harboured an oriT-containing plasmid expressing either a WT tRNA^Ser^_UGA_ (encoded by the *serT* gene) or a tRNA^Ala^_CGA_-tRNA^His^_UGA_ operon (derived from anticodon-swapped *alaT* and *hisR* genes). Recipient C6Δ3 and C6Δ3_murE^ref^ strains both contain a plasmid expressing the tRNA^Ala^_CGA_-tRNA^His^_UGA_ operon, which reassigns TCG codons to alanine and TCA codons to histidine. In C6Δ3, both donor strains successfully produced transconjugants, including the *serT* mobile genetic element. In C6Δ3_murE^ref^ recipients, however, only the reassigned tRNA operon could be conjugated into the genomically code-locked, while the *serT* mobile genetic element could not. Numbers are calculated based on colony counts after spreading serial dilutions onto plates containing the relevant antibiotics. An asterisk indicates a lack of detectable transconjugants.

By introducing tRNA^Ala^_CGA_ and tRNA^His^_UGA_ (engineered alanyl and histidyl tRNAs which reassign TCG codons to alanine and TCA codons to histidine, respectively^11^) into C6Δ3, we generated a strain with a refactored genetic code (**Fig. 2b**). To test the viability of refactoring on the genome, we kept histidine codons constant and focussed on the reassignment of GCN (alanine) codons to TCG. As a trial, we initially refactored *murE*, an essential gene in the division and cell wall biogenesis (*dcw*) cluster, which has previously been useful for evaluating a variety of recoding schemes^*9,23*^. Following use of a lambda red and CRISPR/Cas9-based system to replace genomic DNA with refactored synthetic DNA^24^, next-generation DNA sequencing (NGS) analysis of post-integration clones showed that refactored codons could be integrated into the *murE* sequence (**Extended Data Fig. 2a**). The most densely refactored clone, C6Δ3_murE^ref^, contained 61 TCG codons, replacing 92% of GCN codons present in the parental *murE* gene (**Fig. 2c**). Additionally, we refactored histidine codons on the genome, replacing up to 100% of CAY codons within the *murE* gene (**Extended Data Fig. 3a-d)**.

As expected due to incompatibility between refactored and WT codes, this *murE*-refactored strain displayed complete resistance to conjugative import of plasmids containing *serT* (the native gene for tRNA^Ser^_UGA_, which decodes TCN codons with serine), whereas a comparable strain, which also harboured the tRNA^Ala^_CGA_-tRNA^His^_UGA_ operon but was not genomically code locked, lost this genetic firewall to thus succumb to invasion by the mobile genetic element (**Fig. 2d**). Furthermore, this property in genomically-locked cells was not conditional on the presence of antibiotics.

### Refactoring throughout the *E. coli* genome

With a method to establish and evaluate genomic refactoring, we next decided to investigate the extent to which refactoring could be accommodated across the entire *E. coli* genome. We first improved the efficiency of integrating synthetic DNA harbouring refactored genes, as the previous method did not reliably generate refactored clones (**Supplementary Table 2**). In addition to a second gene within the *dcw* cluster, we also targeted genes in distal regions of the genome with functions essential to separate biological processes, such as translation and metabolism (**Fig. 3a-f**). For example, we targeted the *ileS* gene, encoding the isoleucyl-tRNA synthetase, refactoring 76 of its 92 GCN codons to TCG (**Fig. 3f**).

**Fig. 3.**
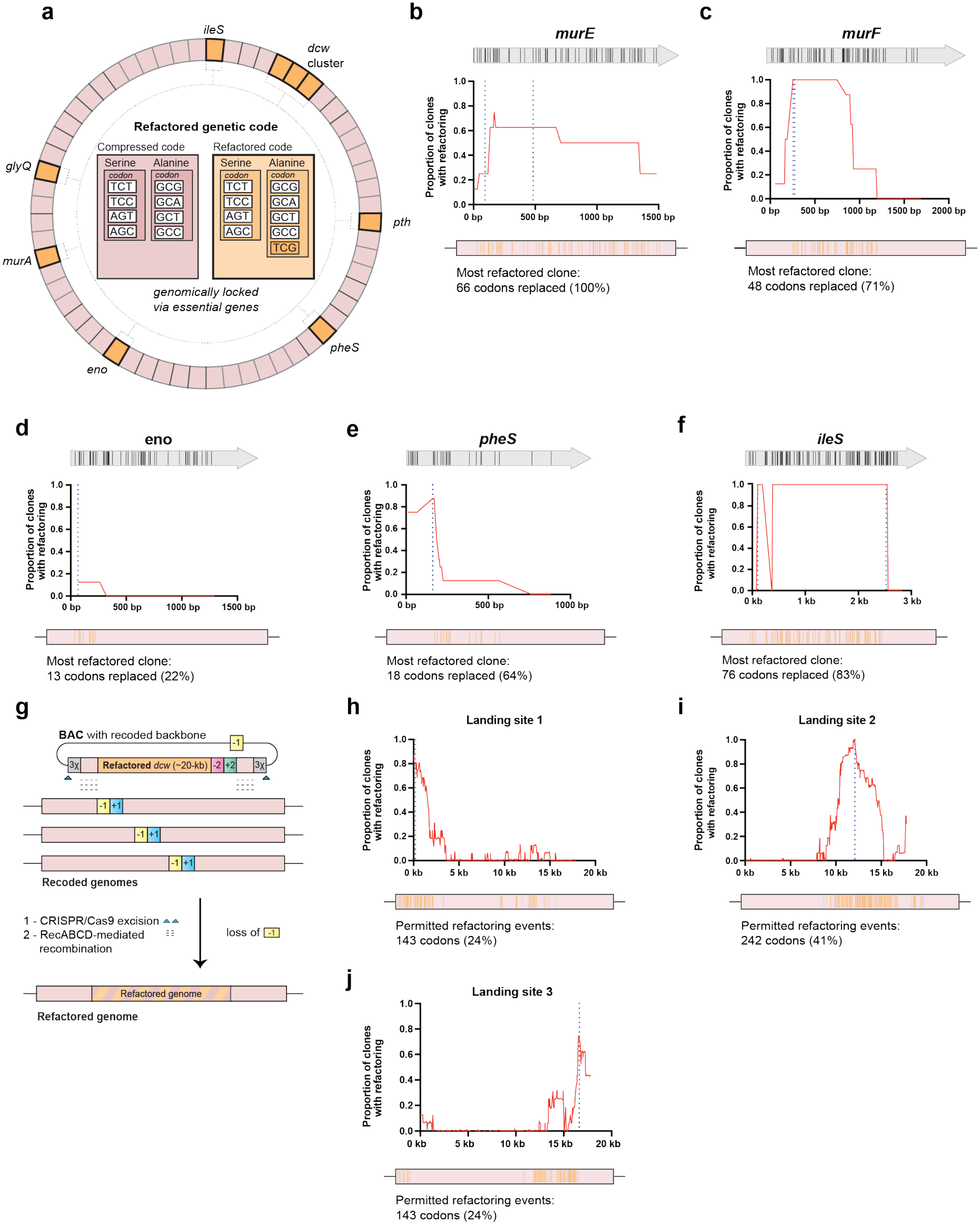
Refactoring the genetic code across the *E. coli* genome. **(a)** Position of genes targeted for refactoring. Twenty-one genes spread across the genome with a range of functions, for example genes in the division and cell wall biogenesis (*dcw*) cluster (*murE* and *murF*), genes for enzymes in the glycolytic pathway (*eno*), and genes for aminoacyl-tRNA synthetases (*ileS, pheS, glyQ*). **(b-e)** Integration of refactored codons on the C6Δ3 genome. Above each graph, vertical black lines within the grey box indicate the position of target GCN codons in a given gene. The blue dotted lines represent the positions of the protospacer adjacent motifs (PAM), at which integration was required to allow cells to overcome negative selection induced by CRISPR/Cas9 cutting. The red line indicates the proportion of sequenced colonies that incorporated a refactored codon at the given position (n=8 for each gene). Below each graph is a depiction of the positions of GCN to TCG refactoring events (vertical orange lines) integrated in the most refactored clone for each gene. **(f)** Genomic integration of refactored codons into the *ileS* gene of Syn61Δ3(ev5), as described above. The red line indicates the proportion of sequenced colonies that incorporated a refactored codon at the given position (n=1). **(g)** Genomic integration of refactored sequence harboured on a BAC. The recoded BAC harbours ∼20 kb of refactored *dcw* sequence followed by a double selection cassette (indicated by the pink and green boxes; −2 represents sacB, conferring sucrose sensitivity, +2 represents cat, providing chloramphenicol resistance). This is flanked by 3 kb of homology to the up- and downstream regions on the recoded genome and three chi-sites at the 5’ and 3’ ends to encourage RecABCD-mediated recombination. Blue triangles represent spacer RNAs that program cleavage at the indicated positions. When transformed into target cells expressing Cas9, the BAC is linearised. Target cells also contain a genomically integrated double selection cassette (indicated by the yellow and blue boxes; −1 represents rpsL, conferring streptomycin sensitivity, +1 represents kanR, providing kanamycin resistance). Upon induction of Cas9 and RecABCD-mediated recombination, selection for loss of -1 sensitivity allows for the isolation of colonies that have integrated synthetic sequence, yielding a chimeric genome with both code compressed and refactored sequence (orange/pink). **(h-j)** Genomic integration of refactored *dcw* sequence. The blue dotted vertical line marks the position of the negative selection marker in the pre-integration genome. The red line indicates the proportion of sequenced colonies that incorporated a refactored codon at the given position (n=48 for each recombinase).

To further probe the degree of refactoring that can be tolerated by cells, we assembled a bacterial artificial chromosome (BAC) to enable the integration of refactored synthetic DNA across larger sections of the genome and thus across multiple genes simultaneously. We first generated a BAC to enable refactoring across the 20-kb *dcw* cluster by RecA-mediated integration of refactored synthetic DNA. Following delivery of this BAC and induction of RecA and Cas9 expression, we selected for clones which had lost a genomically integrated marker within the cluster by recombining in refactored DNA (**Fig. 3g**). NGS analysis of the resulting clones revealed the integration of up to 200 refactored codons, mostly within a few kilobases of the negative selection marker (**Fig. 3h-j, Supplementary Table 2**). To encourage more widespread integration, we explored alternative recombination approaches, including using CspRecT in place of RecA (**Extended Data Fig. 2e, Supplementary Table 2**) or applying positive selection at the 3’ end in addition to negative selection at the 5’ end (**Extended Data Fig. 2f**). The latter strategy yielded clones with a similar total number of integrated codons, largely concentrated near the 5’ and 3’ ends, while the intervening synthetic DNA was crossed out in favour of maintaining the original recoded genomic sequence (**Extended Data Fig. 2g, Supplementary Table 2**). Once refactored DNA was stably integrated onto the genome, the resultant code-locked cells decoded TCG codons as alanine (**Extended Data Fig. 4**) and did not show a significant decrease in growth rate. Within the *dcw* cluster strains, when comparing growth with varying degrees of refactoring, we found no correlation between the number of refactored codons and common metrics of fitness (**Extended Data Fig. 2h**). In total, across separate strains we refactored 21 genes throughout the *E. coli* genome (**Fig. 3a, Supplementary Table 2**).

### Genomically-locked bidirectional genetic isolation via construction of a strain with multiple refactored genes

To extensively refactor the genetic code in a single genome, we combined refactored genes into a single strain via a conjugative genome assembly approach (**Fig. 4a, Extended Data Fig. 5a**)^25,26^. With a donor strain harbouring a refactored *ileS* gene and a recipient strain harbouring a refactored *murE* gene (C6Δ3_murE^ref^), we generated a transconjugant strain harbouring both refactored genes. As the sharing of distal regions of the genome between these two strains was enabled by their shared genetic code, we chose to test the genetic firewall created by refactoring on the genome (**Fig. 4a**). With an MDS42 donor we saw no conjugation of a WT genetic code genomic region into a refactored recipient, demonstrating the obstruction of incoming genetic information. Meanwhile, the *ileS* donor, which could conjugate into the aforementioned refactored *murE* strain, showed no conjugation into WT genetic code recipients, i.e. refactoring prevented the spread of genes from our synthetic strain into WT genetic code-based organisms (**Fig. 4b**). In effect, the refactoring of a single essential gene (*ileS*) insulated at least the flanking 180 kb of genome from incoming and outgoing exchange with WT genetic code-based strains. We additionally tested conjugative conditions which allowed for internal crossovers between the refactored *ileS* gene and the selective pressure for transconjugant formation (kanamycin resistance gene), which demonstrated that refactoring essential genes insulates on average ∼216 kb of downstream genomic sequence (**Extended Data Fig. 6, Supplementary Table 3**). These experiments demonstrate that genomic refactoring enables the biocontainment of large sections of genome.

**Fig. 4.**
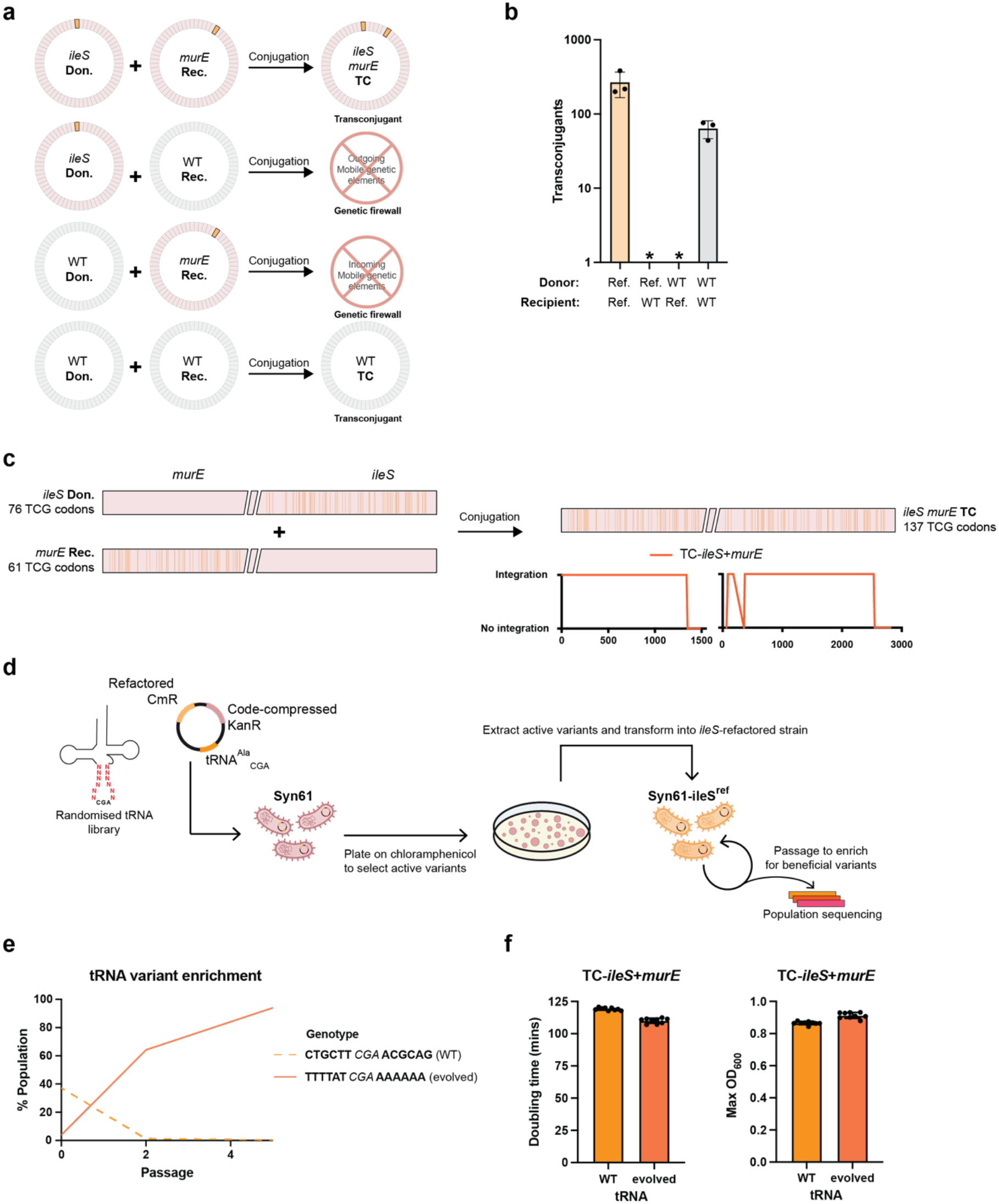
Combining refactored genomic regions demonstrates bidirectional genetic isolation and generates a strain in which tRNA evolution improves fitness. **(a)** Large genomic sections harbouring recoded (pink) as well as refactored (orange) genes from a donor strain (Don.) can be combined into a recipient strain (Rec.) via a conjugative assembly approach. A donor with a refactored *ileS* gene can conjugate into a recipient strain harbouring a refactored *murE* gene – this yields a combined transconjugant strain with both *ileS* and *murE* refactored. WT genetic code strains (grey), such as MDS42, cannot act as donors or recipients with synthetic strains harbouring refactored genes on their genomes – this generates a genetic firewall. **(b)** Quantification of transconjugants generated from a refactored *ileS* donor or a WT donor with either a refactored *murE* recipient or a WT recipient. This experiment was performed in triplicate. An asterisk indicates a lack of detectable transconjugants. **(c)** Next-generation DNA sequencing (NGS) analysis of a transconjugant generated from a refactored *ileS* donor and a refactored *murE* recipient. A refactoring landscape demonstrates the uptake into a single strain of all GCN to TCG refactoring events in *ileS* as well as the maintenance of all such refactoring events in *murE*. **(d)** tRNA directed evolution schematic. A randomised anticodon stem-loop library of the tRNA^Ala^_CGA_ gene was transformed into a code-compressed Syn61 strain. Plating on chloramphenicol plates selected for tRNA variants which could translate a refactored chloramphenicol resistance gene (CmR^ref^). Plasmids harbouring active variants were extracted and transformed into a Syn61 strain with a refactored *ileS* gene, followed by passaging to enrich for the most fit cells. NGS of the enriched populations led to the identification of the most active tRNA variants. **(e)** tRNA variant enrichment quantified by NGS of passaged cells. After 4 days, the tRNA variant with the 5’ – TTTTAT*CGA*AAAAAA – 3’ anticodon stem-loop sequence was most enriched. The anticodon is in italics. **(f)** Fitness comparison pre- and post-evolved tRNA into the *ileS*-*murE* transconjugant strain.

With the refactored *ileS*-*murE* transconjugant strain now harbouring 137 total refactoring events (**Fig. 4c**), we investigated whether increasingly refactored cells experience an accumulative fitness defect. Compared to the individual donor and recipient strains, the combined transconjugant strain had a noticeably increased doubling time and decreased maximum OD_600_ (**Extended Data Fig. 5c-e**). With an increasing number of TCG codons to decode, a potential limiting factor for refactoring is the activity of the chimeric tRNA^Ala^_CGA_, which differs from the native *alaT* by a UGC to CGA anticodon swap. We therefore subjected this tRNA to a directed evolution campaign (**Fig. 4d, Extended Data Fig. 7a**). After randomising the 12 nucleotides flanking the CGA anticodon, we subjected our tRNA library to a selection to decode TCG codons as alanine, first in the plasmid-encoded CmR^ref^ gene (a chloramphenicol acetyltransferase gene with 15 GCN codons refactored to TCG) and subsequently in the genomically-encoded *ileS*^*ref*^ gene. This two-step selection process led to the identification of the tRNA variant era-tRNA^Ala^_CGA_ (evolved and reassigned *alaT*-tRNA^Ala^_CGA_), which was enriched 91-fold compared to the parental tRNA^Ala^_CGA_ (**Fig. 4e, Extended Data Fig. 7b**). While not only showing reduced wobble into TCA decoding in a fluorescent reporter (**Extended Data Fig. 7c**), this variant also outcompetes the parental tRNA in a mixed culture setup (**Extended Data Fig. 7d**) and leads to significant improvement in both doubling time and maximum OD_600_ of the refactored *ileS-murE* transconjugant strain (**Fig. 4f**). Additionally, we subjected the refactored *ileS*-*murE* transconjugant strain to an adaptive evolution campaign, where we targeted *murE* and *ileS* with a synonymised library of N-terminal codons to improve the expression of these refactored genes (**Extended Data Fig. 8a)** – this yielded refactored strains with improved fitness as well as N-terminal edits on *murE* and *ileS* (**Extended Data Fig. 8b-e)**.

### Selective genetic communication in a complex environment

With improved fitness and the antibiotic-independent maintenance of refactoring, it was then possible to test in mixed species communities the new-to-nature properties afforded by orthogonal genetic codes. This allowed us to test the ability of a C6Δ3 refactored strain to selectively receive genetic messages which native community members cannot.

Into mixed community models of mouse-derived microbiota, we introduced WT *E. coli* S17 donor cells carrying a conjugatable broad-host range plasmid harbouring (i) a code-compressed sfGFP gene and (ii) a CmR^ref^ gene. We also introduced C6Δ3_murE^ref^ cells carrying tRNA^Ala^_CGA_ to the population (**Fig. 5a**). We expect the code-compressed sfGFP to be expressed in any native members of the community that are able to receive the plasmid by conjugation and efficiently replicate it. In contrast, CmR^ref^ should only be accurately translated by refactored recipients. This provided our *in vitro* setup for selective genetic communication in gut-derived communities.

**Fig. 5.**
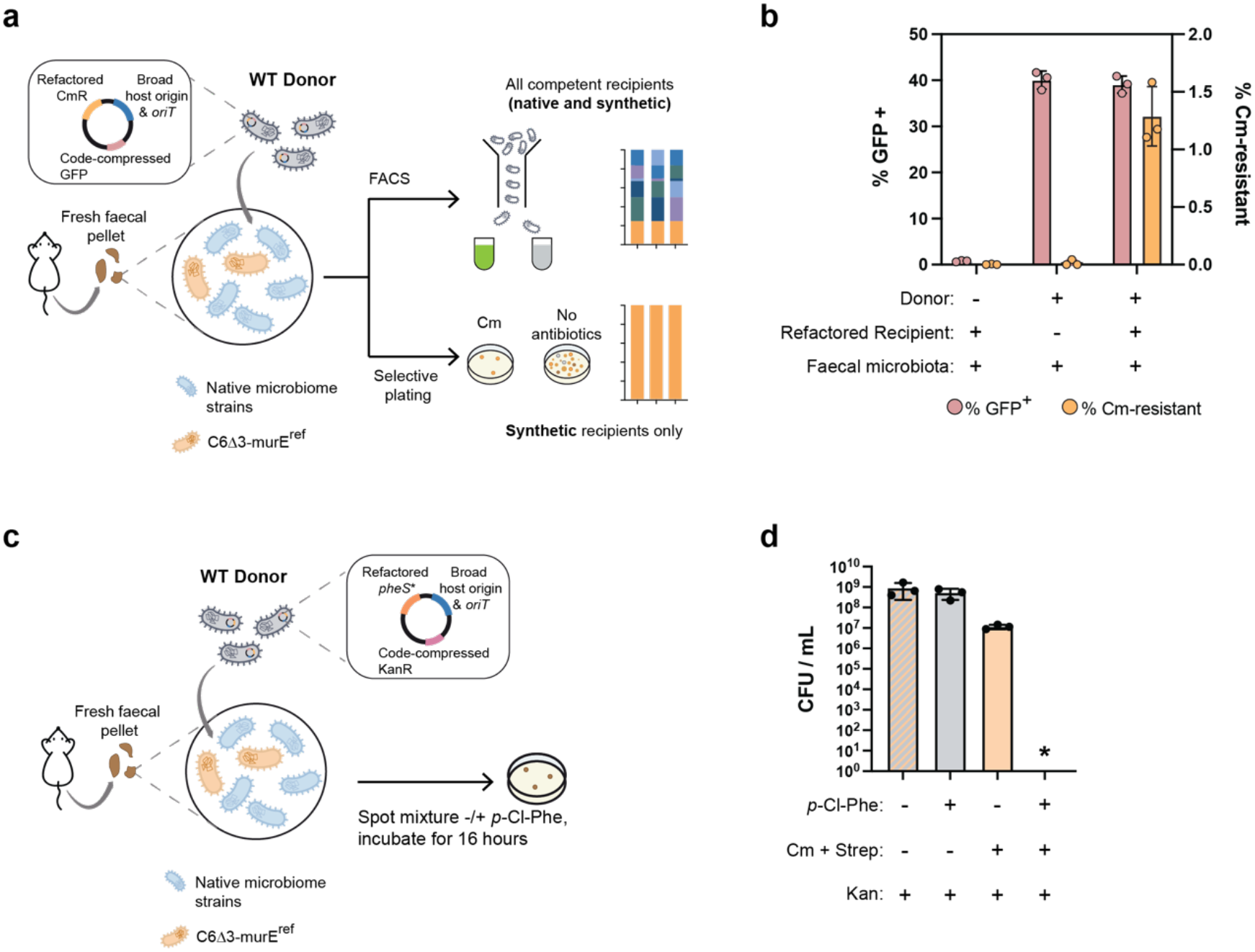
Selective genetic communication in a complex microbial community. **(a)** Schematic of *in vitro* selective horizontal gene transfer setup. The genomically-code locked C6Δ3_murE^ref^ was spiked into a complex microbial community derived from fresh faecal pellets. A WT donor harbouring a plasmid expressing a code-compressed GFP gene and a refactored CmR gene was added to the population. Following overnight incubation, FACS was used to identify strains that had taken up the plasmid from the donor by conjugation, while plating on selective agar plates identified strains capable of decoding the refactored message. **(b)** Quantification of selective gene delivery and decoding to the refactored C6Δ3_murE^ref^ strain. FACS analysis of GFP positive (GFP^+^) cells shows that only in the presence of the donor strain will the native microbiota receive and translate the code-compressed GFP gene, thus turning green (**Extended Data Fig. 9a-j**). Only when the refactored recipient is spiked in, the selective delivery and decoding of the refactored CmR gene yields a population of chloramphenicol-resistant colonies (**Extended Data Fig. 9k**). **(c)** With a faecal pellet extract community, as described in panel (a), a WT donor strain harbouring a refactored *pheS\** gene (encoding a mutant phenylalanyl synthetase which incorporates *p*-Cl-Phe throughout the proteome) conjugates a functional toxin only to refactored recipients. Refactored C6Δ3 recipients, selected as transconjugants with the addition of kanamycin (Kan), selectively die upon addition of *p*-Cl-Phe. **(d)** Selective delivery and reading of the refactored *pheS\** gene to refactored cells leads to their *p-*Cl-Phe dependent depletion from a mixed community. *p*-Cl-Phe dependent toxicity is only seen in the presence of chloramphenicol and streptomycin (Cm+Strep), which selects for refactored transconjugants but not native microbiota members. Colony forming units per mL (CFU/mL) were based on colony counts of serial dilutions on plates containing the indicated selection agents. An asterisk indicates a lack of detectable transconjugants.

In faecal pellet-derived communities, the same donor and recipient strains were spiked in to investigate selective genetic communication. Following incubation to allow for conjugation, 16S profiling showed that species belonging to 15 different genera were present at detectable levels after the overnight incubation in aerobic conditions (**Extended Data Fig. 9a**). We used fluorescence-activated cell sorting (FACS) and subsequent 16S profiling to quantify the spread of the code-compressed sfGFP gene into multiple members of the community as well as the C6Δ3_murE^ref^ strain, demonstrating that this broad-host range plasmid can be conjugated throughout the community (**Fig. 5b, Extended Data Fig. 9a-j**). We also plated the post-incubation populations on plates supplemented with chloramphenicol to assess selective delivery and reading of CmR^ref^, which we hypothesized would only be able to be delivered and read in refactored strains. Indeed, chloramphenicol resistance was only seen when the refactored C6Δ3_murE^ref^ recipient was added to the community, and NGS of the chloramphenicol-resistant populations confirms that they consist only of C6Δ3_murE^ref^ refactored recipients (**Fig. 5b, Extended Data Fig. 9k**). With a similar experimental setup for selective HGT, we also demonstrated selective transfer of a toxic gene into a refactored strain (**Fig. 5c, Extended Data Fig. 10a**). Using a conjugative plasmid harbouring a refactored *pheS\** gene, encoding for a mutant phenylalanyl-tRNA synthetase which toxifies the proteome in the presence of *p*-Cl-Phe^27,28^, we completely removed refactored transconjugants without affecting native cells (**Fig. 5d, Extended Data Fig. 10a, b**). This enabled targeted depletion of the synthetic strain from a mixed population, presenting a selective strategy for organismal biocontainment. In a competitive setting with a complex community, these data demonstrate how refactoring the genetic code enables the selective communication of a refactored message with our intended synthetic bacterium without communicating with the native microbiome.

### Refactoring enables new-to-nature properties in the mouse gut

To evaluate the utility of a refactored genetic code in a more physiologically relevant setting – with a microbiome present - we then introduced refactored C6Δ3 cells into the mouse gut (**Fig. 6a**). We first boosted colonisation levels via antibiotic pretreatment of mice (**Extended Data Fig. 11a, b**), which increased C6Δ3 levels while maintaining a considerable level of gut microbiome species diversity (**Extended Data Fig. 11c**).

**Fig. 6.**
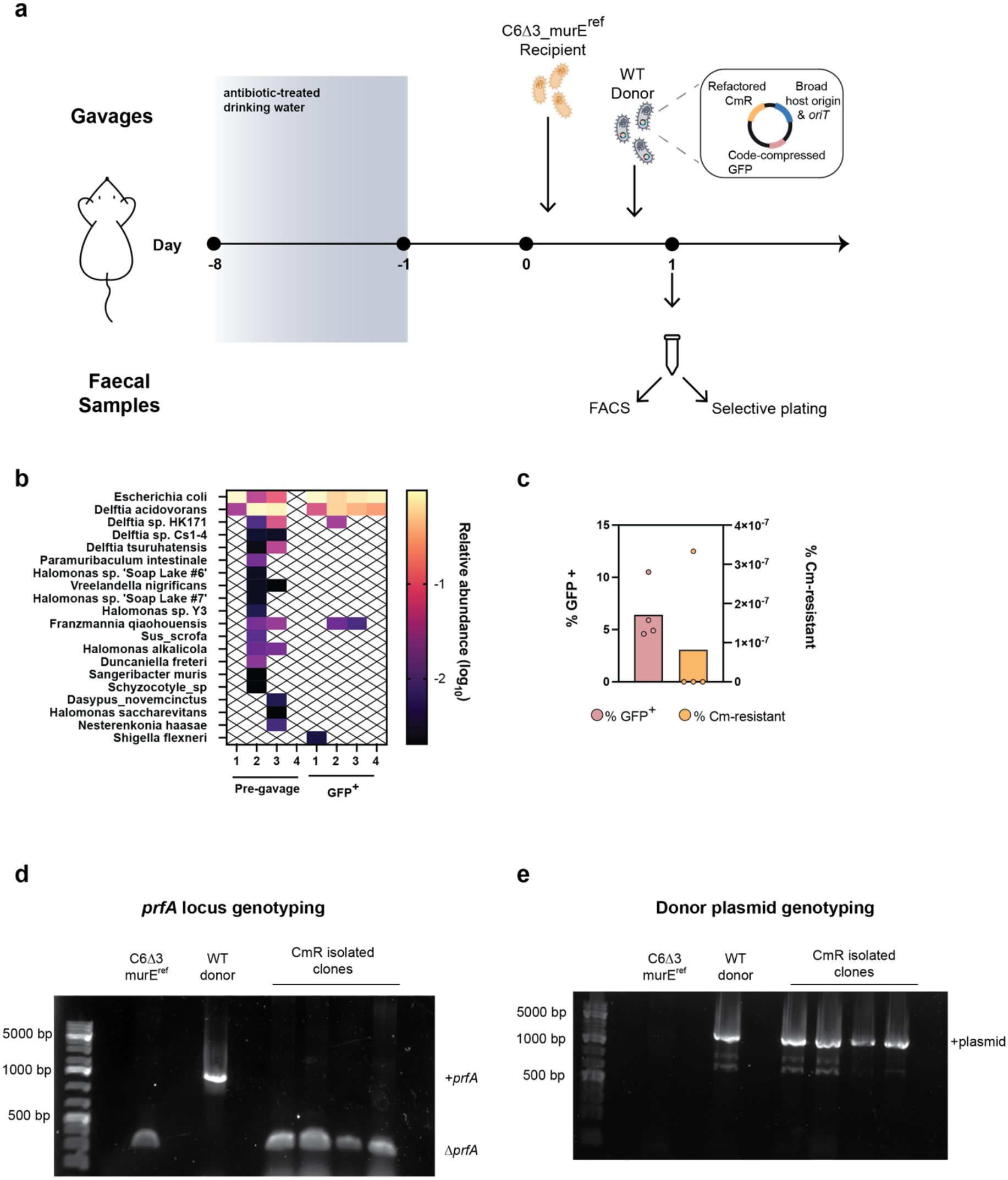
Selective genetic communication with a synthetic bacterium in the mouse gut. **(a)** Schematic of selective genetic communication in the mouse gut. Within the gut of antibiotic pretreated mice (**Extended Data Fig. 11b**), oral gavage of refactored C6Δ3 cells is followed by gavage of a WT donor strain. Conjugation *in situ* of the plasmid harbouring the code-compressed sfGFP gene and the refactored CmR^ref^ gene leads to i) the general delivery of the code-compressed sfGFP gene to synthetic and native bacteria but only the ii) selective delivery and functional activity of chloramphenicol resistance to refactored recipients. **(b)** 16S rRNA profiling of the GFP-positive strains which received the donor plasmid and translated the GFP gene, representing a variety of competent bacterial members present in the gut microbiome of the mice gavaged in panel (a). Samples were taken from each replicate either pre-gavage or post-sorting for GFP-positive populations. A variety of bacteria are present in the microbiome of the mice used for the selective genetic communication experiment (**Extended Data Fig. 11c**). **(c)** Quantification of selective gene delivery and decoding to the refactored C6Δ3_murE^ref^ strain in the mouse gut. Following the isolation of faecal pellets from mice, FACS analysis of GFP positive (GFP+) cells shows that in the presence of the donor strain members of the native microbiota receive and translate the code-compressed GFP gene (pink bar). The selective delivery and decoding of the refactored CmR^ref^ gene in the refactored recipient C6Δ3_murE^ref^ yields chloramphenicol-resistant colonies (orange bar). **(d,e)** Genotyping of recipient colonies which selectively received and decoded the CmR^ref^ plasmid. Chloramphenicol-resistant colonies were picked and genotyped by PCR for the *prfA* locus, with C6Δ3_murE^ref^ strains demonstrating the lack of this gene compared to a +*prfA* WT control strain (d). To confirm that the chloramphenicol-resistant synthetic bacteria received the refactored donor plasmid, genotyping was performed by PCR for the plasmid backbone (e).

To investigate selective genetic communication within the mouse gut, we sequentially introduced C6Δ3_murE^Ref^ and a WT donor into mice by oral gavage (**Fig. 6a**). Within a native community of multiple bacterial members, as determined by 16S taxonomic profiling (**Fig. 6b**), only the intended C6 strain received the CmR^ref^ gene and exhibited chloramphenicol resistance (**Fig. 6c, d**). In a physiologically relevant setting, these data demonstrate how refactoring the genetic code enables the selective communication of a refactored message with our intended synthetic bacterium without communicating with the native microbiome.

## Discussion

Refactoring the genetic code orthogonalizes the genetic material of a synthetic organism from that of the WT genetic code, blocking refactored genetic material from interacting with the environment. As engineered microbes increase in utility for confronting global challenges, such as carbon capture, bioremediation, or biotherapeutics, such safeguarding mechanisms will be imperative to prevent the release of genetic material into the environment^29^. Previous attempts at introducing laboratory-created microbes into complex natural environments have led to the unintended leakage of gene circuits, including the escape of a phenol utilization gene circuit in *Pseudomonas* into the native microbial community of a mine^30,31^, the release of recombinant genes in urban wastewater plants^32^, and the propagation of synthetic gene circuits from engineered *P. vulgatus* strains into the microbiome of human patients in a clinical trial^5^.

Beyond the biocontainment of genes harboured on plasmids, our strategy to refactor the genome locks not just the refactored genetic code itself for that organism but also the specific regions of the genome harbouring refactored genes. This enables the antibiotic-free maintenance of refactored genetic codes, which overcomes previous antibiotic-based approaches that would kill native microbes and thus preclude the use of genetically isolated strains in complex communities. Moreover, genomic refactoring enables genetic isolation without the need for accessory plasmids to maintain the orthogonal genetic code, which we demonstrated may lead to loss of the code in competitive conditions (**Fig. 2d**). We show that refactoring hundreds of GCN codons to TCG throughout a single genome provides robust biocontainment for genes within ∼216 kb of refactored essential genes. Looking forward, extensively integrating synthetic DNA with refactored genetic code, coupled with iterative fitness improvements (e.g. further tRNA evolution), will further ensure intrinsic biocontainment can be extended throughout the entire genome.

Selective genetic communication within a complex community enables the reprogramming of introduced microbes without compromising the integrity of a native microbiota. Beyond selectively delivering and reading a synthetic gene for a reporter protein, our approach could be complemented with use of the CAST-based integration of entire synthetic gene circuits^3^. Notably, we demonstrate that the selective transfer and decoding of a toxic gene enables the selective depletion of our introduced synthetic strain without affecting the abundance of native organisms. With a WT toxic gene, this depletion paradigm could be flipped, generating bacterial antagonism to increase the abundance of a synthetic strain. In this work, however, we chose to demonstrate selective killing of our synthetic strain, presenting a selective strategy for biocontainment at the organismal level^33^.

While the refactored C6Δ3 strain did not survive long in the mouse gut, our data presents a proof of principle for selective genetic communication in a complex community – in this case into the gut of antibiotic-pretreated mice which still harboured native microbiome members. The use of germ-free models of mice could be explored^13^, but this approach would not provide any native community members to explore hypotheses about the new-to-nature properties afforded by refactored genetic codes.

Future work will focus on not only improving the fitness of *E. coli*-based recoded strains in complex communities within the gut, but also the total synthesis of recoded genomes for distinct commensal bacteria. These advances would enable long-term engraftment and investigation of new-to-nature functions for microbiome reprogramming.

## Supporting information

Supplementary figures with Methods

## Data and code availability

The authors agree to provide any data or materials and strains used in this study upon request, with plasmid sequences and scripts available on Zenodo (https://doi.org/10.5281/zenodo.24194246).

## Acknowledgements

We thank the Biological Services and ARES staff for their technical assistance with mouse experiments, and the flow cytometry core for assistance with FACS experiments. We thank Dr Catarina Franco and Dr Farida Begum for help with mass spectrometry sample preparation and data analysis, performed at the Biological Mass Spectrometry and Proteomics Facility of the Medical Research Council Laboratory of Molecular Biology, Cambridge, UK.

## Author contributions

D.K.R. and W.E.R. performed experiments, with advice from N.R.R. for mouse experiments.

W.E.R. supervised the project and wrote the manuscript, together with D.K.R and N.R.R.

W.E.R. conceived the project, with input from D.K.R.

## Additional information

Materials and Methods

Extended Data Figures 1-11

Supplementary files 1-3

