## Supplementary figures with Methods for "Genetic code refactoring enables selective genetic communication in the gut microbiome"

Corresponding author: wesr@mrclmb.ac.uk


**The PDF file includes:**

Extended Data Figures 1 to 11

Materials and Methods

References

**Additional Supporting Information (not provided in this file):**

Supplementary files 1 to 3

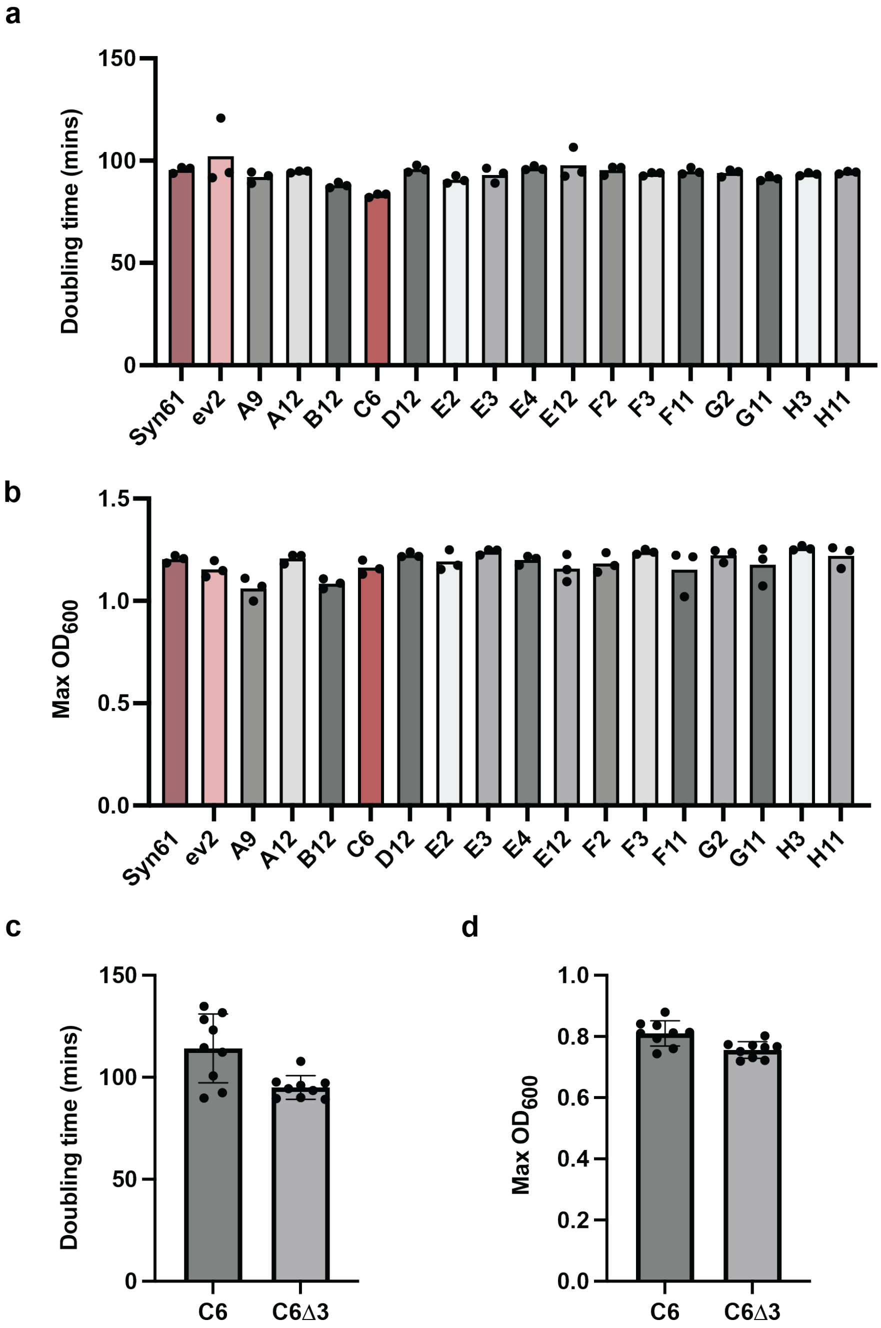


**Extended Data Fig. 1. Fitness improvement of Syn61 strains.**

**(a, b)** Growth comparison of evolved clones with on-target mutations. All strains contained the recombineering plasmid pFR156_CDFGm_pAra_CspRecT_MutL-E32K[1] and growth was measured in 2xYT supplemented with gentamicin. Controls include the pre-evolution strain (Syn61) and a Syn61 strain previously evolved by random hypermutagenesis (ev2)[2]. Doubling times (a) and maximum $OD_{600}$ (b) were calculated from growth curves measured for n = 3 replicate cultures for each strain.

**(c, d)** Growth comparison of C6 before and after *serU*, *serT* and *prfA* deletion. Both strains contained two plasmids, one harbouring lambda red machinery and the other expressing $tRNA^{Ala}_{UGA}$, and growth was measured in 2xYT supplemented with apramycin and hygromycin. Doubling times (c) and maximum $OD_{600}$ (d) were calculated on the basis of growth curves measured for n = 9 replicate cultures for each strain.

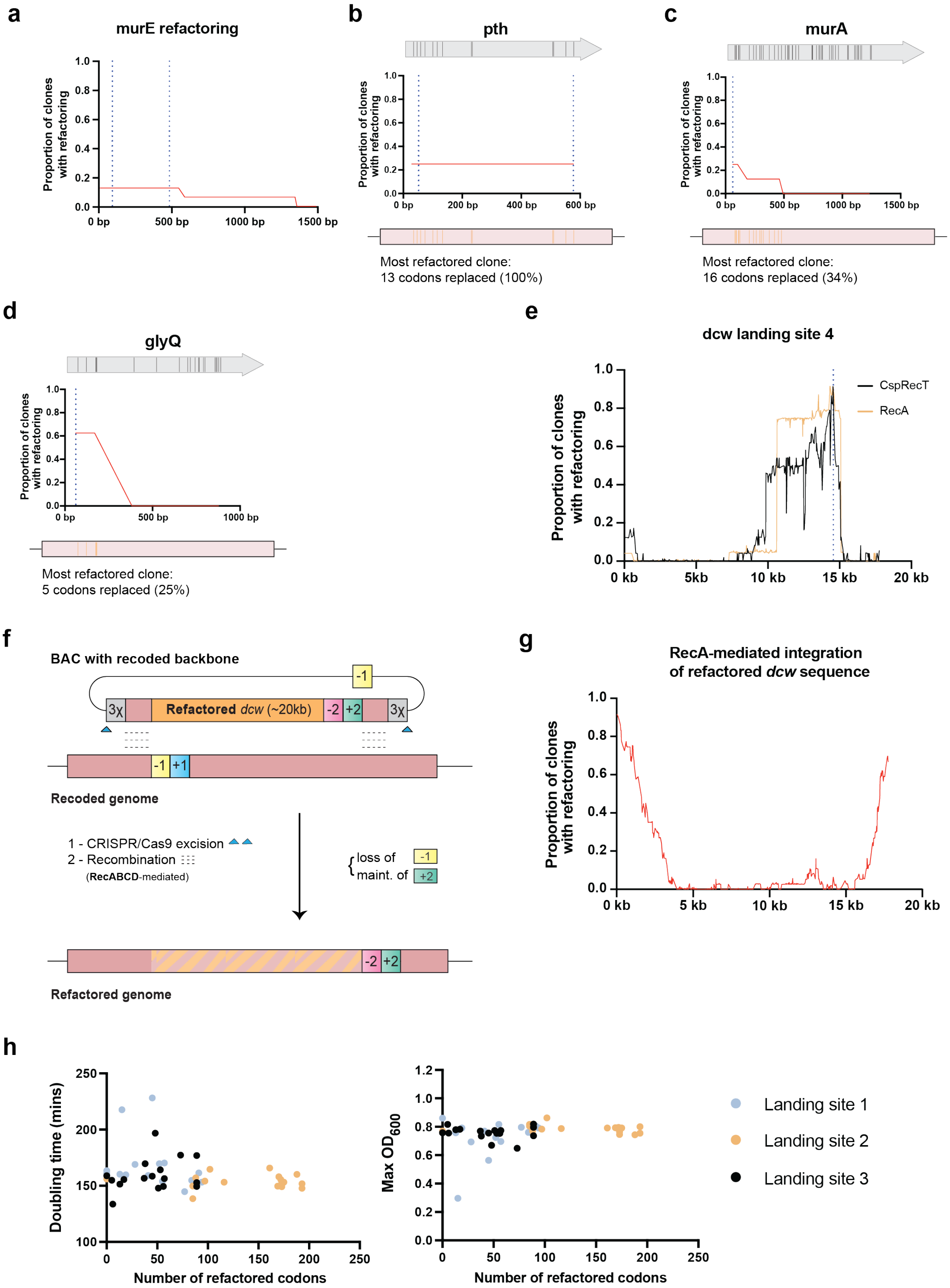


**Extended Data Fig. 2. *dcw* refactoring landscapes and correlation between refactoring events and fitness.**

**(a)** Integration of refactored codons in *murE* on the C6Δ3 genome. The blue dotted lines represent the positions of the protospacer adjacent motifs (PAM), at which integration was required to allow cells to overcome negative selection induced by CRISPR/Cas9 cutting. The red line indicates the proportion of sequenced colonies that incorporated a refactored codon at the given position (n=16).

**(b-d)** Integration of refactored codons on the C6Δ3 genome. Above each graph, vertical black lines within the grey box indicate the position of target GCN codons in a given gene. The blue dotted lines represent the positions of the protospacer adjacent motifs (PAM), at which integration was required to allow cells to overcome negative selection induced by CRISPR/Cas9 cutting. The red line indicates the proportion of sequenced colonies that incorporated a refactored codon at the given position (n=8 for each gene). Below each graph is a depiction of the positions of GCN to TCG refactoring events (vertical orange lines) integrated in the most refactored clone for each gene.

**(e)** RecA-mediated and CspRecT-mediated integration of refactored sequence harboured on a BAC. The vertical blue dotted line marks the position of the landing site. The proportion of sequenced colonies that incorporated a refactored codon at a given position is indicated by the black (CspRecT) and orange (RecA) lines (n=24 for each recombinase).

**(f)** Schematic of integration of refactored sequence harboured on a BAC with both positive and negative selection. We generated a BAC with recoded backbone components for propagation in reassigned strains. The BAC harbours ~20 kb of refactored dcw sequence followed by a dual selection cassette (indicated by the pink and green boxes; −2 represents *sacB*, conferring sucrose sensitivity, +2 represents *cat*, conferring chloramphenicol resistance). This is flanked by 3 kb of homology to the upstream and downstream regions on the recoded genome and three chi-sites at the 5’ and 3’ ends to encourage RecABCD-mediated recombination. Blue triangles represent spacer RNAs that program cleavage at the indicated positions. When transformed into target cells expressing Cas9, the BAC is linearised. Three target strains were used, each with a genomically integrated double selection cassette at a different position within the cluster (indicated by the yellow and blue boxes; −1 represents *rpsL*, conferring streptomycin sensitivity, +1 represents *kanR*, conferring kanamycin resistance). Upon induction of Cas9 and RecABCD-mediated recombination, selection for loss of -1 sensitivity allows isolation of colonies that have integrated synthetic sequence, yielding a chimaeric genome with both code compressed and refactored sequence (orange/pink).

**(g)** Genomic integration of refactored *dcw* sequence. The vertical blue dotted line indicates the position of the landing site, and the red line shows the proportion of sequenced colonies that integrated a refactored codon at the given position (n=37).

**(h)** Growth comparison of refactored clones. All strains contained two plasmids, one harbouring RecA and Cas9 and the other expressing $tRNA^{Ala}_{CGA}$-$tRNA^{His}_{UGA}$, and growth was measured in 2xYT supplemented with apramycin and hygromycin. Doubling times and maximum $OD_{600}$ were calculated on the basis of growth curves measured for three cultures for each strain.

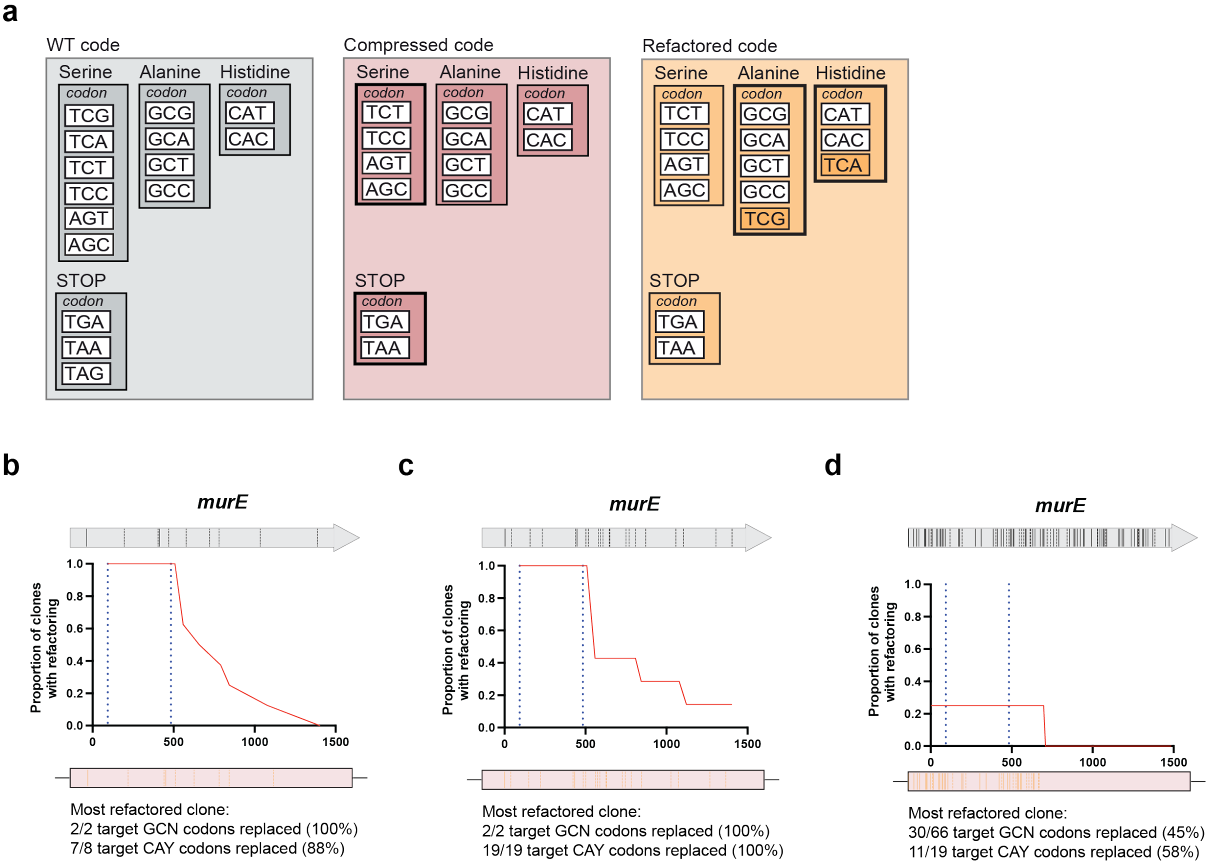


**Extended Data Fig. 3. Genomic refactoring of histidine codons.**

**(a)** Schematic of compressed and refactored codes. Introduction of an engineered $tRNA^{Ala}_{CGA}$ and $tRNA^{His}_{UGA}$ directs incorporation of Alanine at TCG codons, and Histidine at TCA codons (which both are decoded as serine in the WT code, and have no meaning in a compressed code). **(b-d**) Integration of refactored codons in *murE* on the C6Δ3 genome. Above each graph, vertical black lines within the grey box indicate the position of target codons in a given gene, with solid lines corresponding to GCN codons and dotted lines corresponding to CAY. Within the graph, blue dotted lines represent the positions of the protospacer adjacent motifs (PAM), at which integration was required to allow cells to overcome negative selection induced by CRISPR/Cas9 cutting. The red line indicates the proportion of sequenced colonies that incorporated a refactored codon at the given position (n=8 for each gene). Below each graph is a depiction of the positions of GCN to TCG events (solid vertical orange lines) and CAY to TCA events (dotted vertical orange lines) integrated in the most refactored clone.

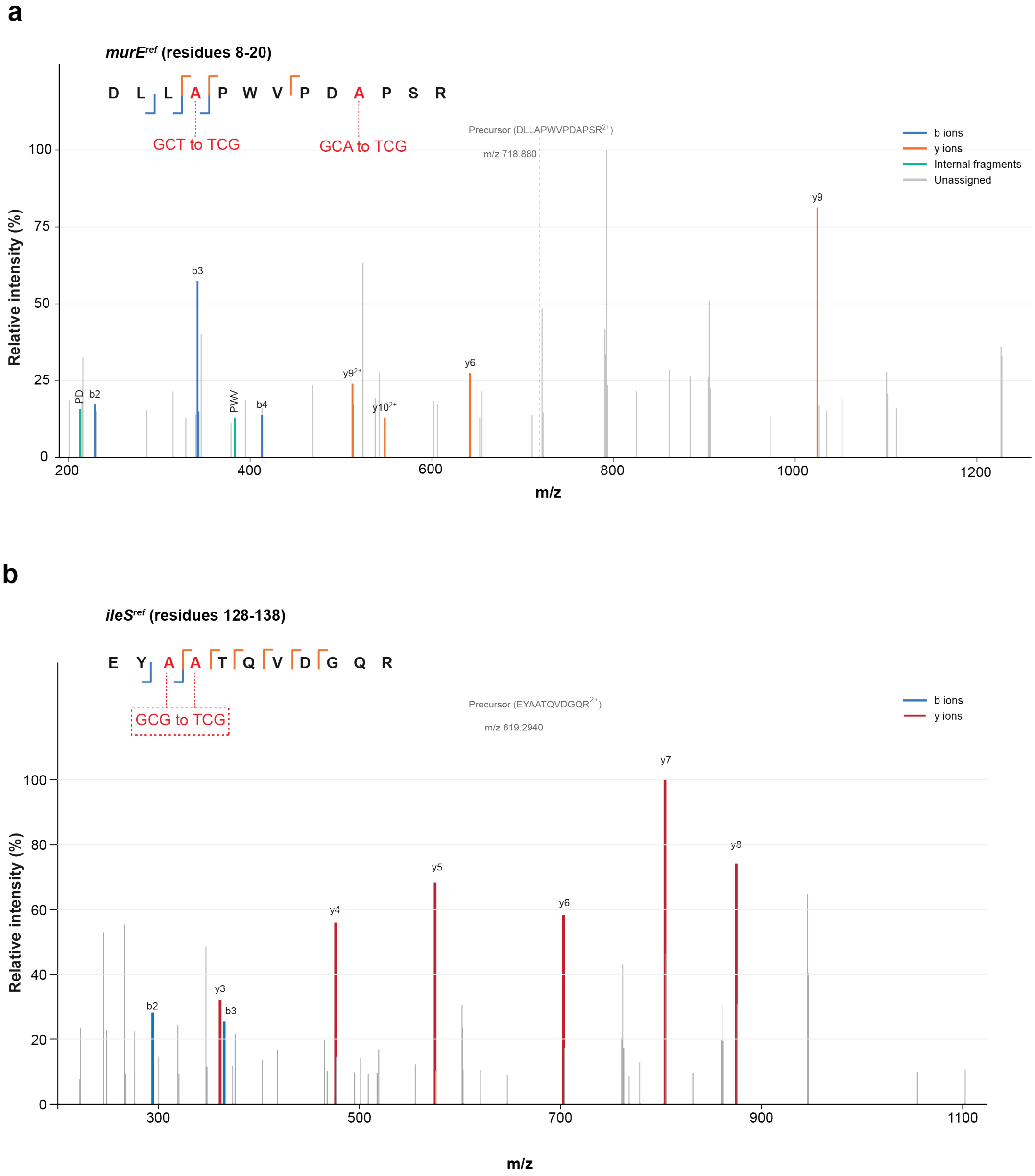


**Extended Data Fig. 4. MS-MS spectra confirm site-specific reassignment of TCG codons to alanine within genomically-encoded essential genes.**

**(a)** C6Δ3 cells with refactored genes (e.g. *murE*) were harvested, trypsin digested, and subjected to tandem mass spectrometric analyses (see Methods for details). Within the tryptic peptide derived from $murE^{ref}$ residues 7-20, there is one GCT to TCG recoding event and one GCA to TCG recoding event (indicated in red font). LC/MS-MS analysis of the fragmentation pattern from this tryptic peptide confirms the faithful reassignment of the TCG codon to alanine at positions 11 and 17.

(**b**) C6Δ3 cells with refactored genes (e.g. *ileS*) were harvested, trypsin digested, and subjected to tandem mass spectrometric analyses (see Methods for details). Within the tryptic peptide derived from $ileS^{ref}$ residues 128-138, there are two GCG to TCG recoding events (red font). LC/MS-MS analysis of this tryptic peptide confirms the faithful reassignment of both TCG codons to alanine at positions 130 and 131.

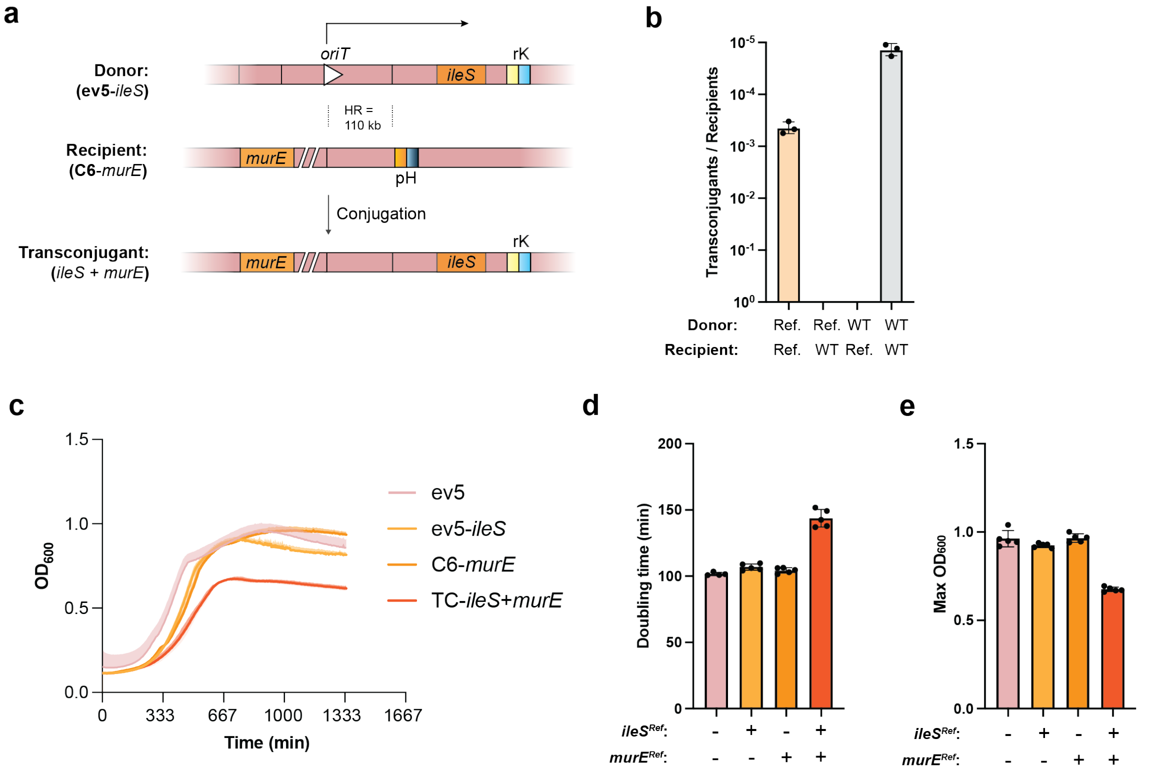


**Extended Data Fig. 5. Generation of transconjugant strain harbouring *ileS* and *murE* refactored genes.**

**(a)** Conjugation schematic with refactored *ileS* donor and refactored *murE* recipient cells. In the *ileS* donor strain an origin of transfer (*oriT*) sequence is placed upstream of the refactored region that is to be donated. The intended region of transfer from the donor strain ends with a positive selection marker (rK; *rpsL-kanR*) at the end of the recoded section, and the donor strain harbours a recoded F plasmid. The refactored *murE* recipient strain harbours a distinct double selection cassette (pH; *pheS*-hygR*) located downstream of a homology region (HR) with the donor recoded section. The recipient also harbours a positive selection marker to enable selection for transconjugants (not depicted, see Methods for details). After initiating conjugation, transconjugants are selected for with the positive selection marker conjugated by the donor (kanamycin), the positive selection marker harboured on the recipient plasmid (chloramphenicol, not shown), and the negative selection (*p*-Cl-Phe) of the recipient marker.

**(b)** Quantification of transconjugants generated from a refactored *ileS* donor or a WT donor with either a refactored *murE* recipient or a WT recipient. Transconjugants were normalised by the number of relevant recipients per conjugation (Transconjugants / Recipients), with total numbers calculated from colonies spotted on agar plates. This experiment was performed in triplicate.

**(c)** Growth curves for individual *ileS* donor and *murE* recipient as well as the transconjugant *ileS* + *murE* refactored strain. $OD_{600}$ measurements were taken by a plate reader and were performed in triplicate.

**(d)** Doubling times for individual *ileS* donor and *murE* recipient as well as the transconjugant *ileS* + *murE* refactored strain. Doubling times were calculated from the growth curves (above), with the mean plotted and error bars representing the standard deviation from the mean.

**(e)** Maximum $OD_{600}$ values for individual *ileS* donor and *murE* recipient as well as the transconjugant *ileS* + *murE* refactored strain. Measurements were performed in triplicate, with the mean plotted and error bars representing the standard deviation from the mean.

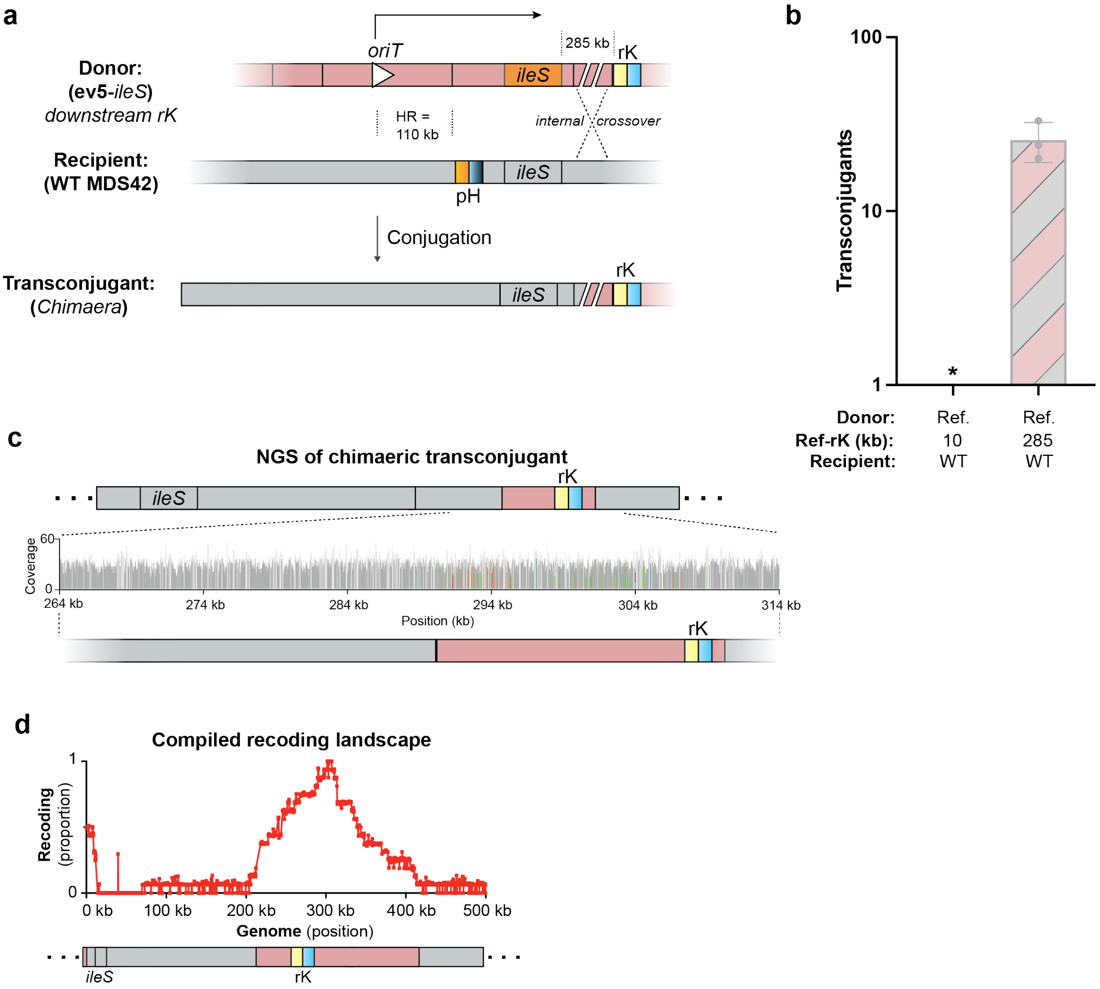



**Extended Data Fig. 6. Genomic insulation of refactored *ileS* with downstream rpsL-kanR donor.**

**(a)** Schematic of conjugation with refactored *ileS* donor and WT MDS42 recipient cells. The *ileS* donor strain contains an origin of transfer (*oriT*) upstream of the refactored region and a positive selection marker (rK; *rpsL-kanR*) 285 kb downstream of *ileS* gene, providing additional genomic sequence for internal crossovers which enable the transfer of recoding watermarked DNA downstream of the *ileS* locus but upstream of the intended *rK* integration locus. The donor strain also harbours a recoded F plasmid. The WT MDS42 recipient strain harbours a double selection cassette (pH; *pheS*-hygR*) located downstream of a homology region (HR) with the donor recoded section. The recipient also harbours a positive selection marker to enable selection for transconjugants (not depicted, see Methods for details), with the conjugation proceeding as described above (**Extended Data Fig. 5a**).

**(b)** Quantification of transconjugants generated from a refactored *ileS* donor with either a refactored *murE* recipient or a WT recipient. Transconjugants were determined by counting colonies spread onto transconjugant selective plates. The donor with an rK marker 10 kb downstream of the refactored *ileS* gene yielded zero colonies, while the donor with an rK cassette 285 kb downstream of the refactored *ileS* gene yielded ~26 colonies per plate. This experiment was performed in biological triplicate. ‘Ref-rK’ refers to the distance between the refactored gene and the *rpsL-kanR* cassette. An asterisk indicates no detected transconjugants.

**(c)** Next-generation sequencing (NGS) of a chimaeric transconjugant clone from the refactored *ileS* donor with 285-kb downstream rK marker and WT MDS42 recipient cells. Read coverage aligned to a WT MDS42 recipient was plotted onto the genomic map harbouring the region with the beginning and end of the recombined transconjugant region. Recoded DNA from the donor (pink) integrated into the WT recipient genome (grey) starting at position ~289 kb and ending at position ~308 kb (**Supplementary file 3**).

**(d)** Compiled recoding landscape (from 16 clones) from the conjugative genome assembly experiment described above in panel (c). The linearized genome schematic beneath the graph depicts the average amount of recoded DNA (pink) transferred from the *ileS* refactored donor into the WT MDS42 recipient genome (grey) (**Supplementary file 3**).

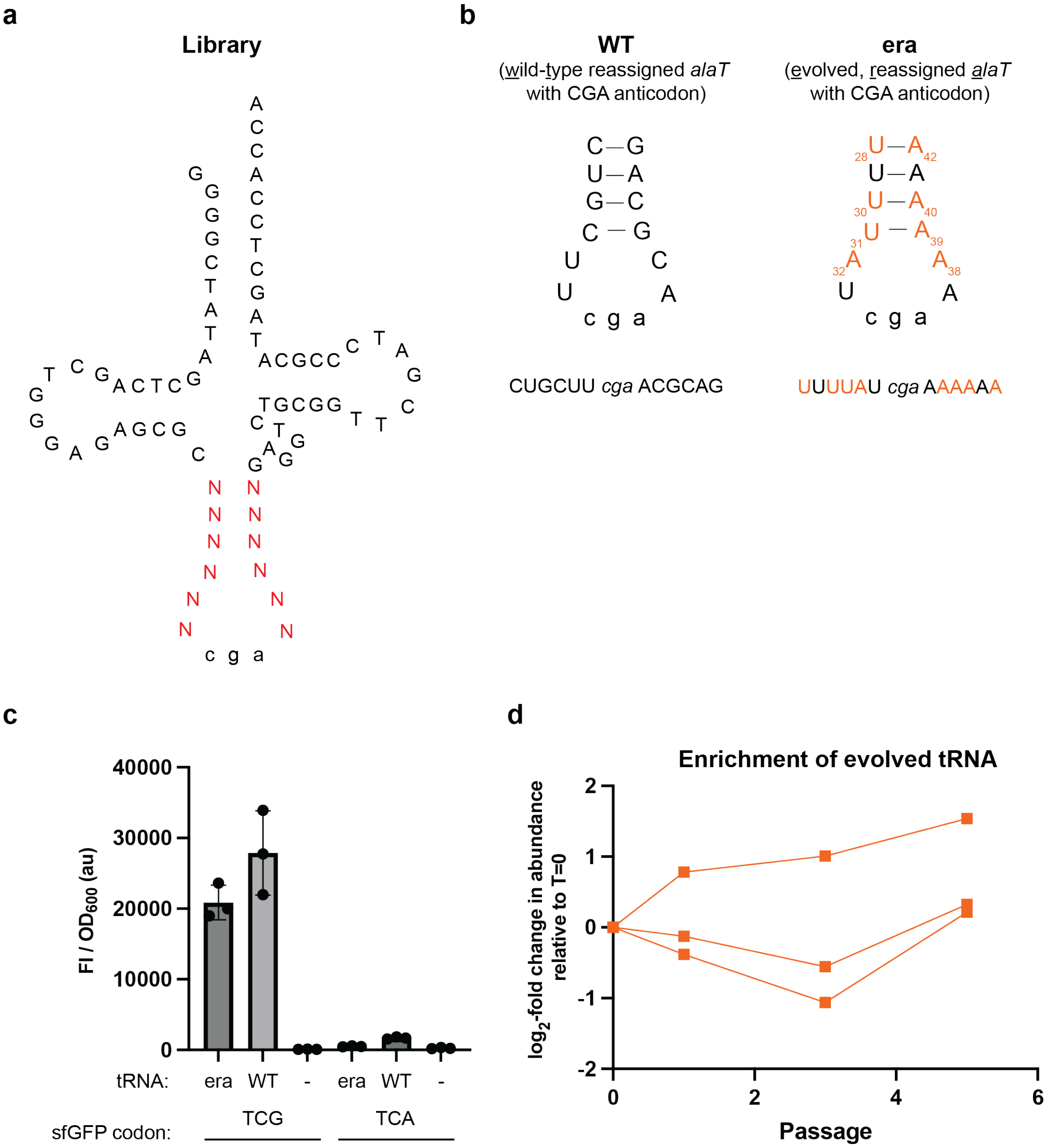


**Extended Data Fig. 7. Directed evolution of $tRNA^{Ala}_{CGA}$.**

**(a)** The anticodon stem loop, i.e. the six nucleotides up- and downstream of the CGA anticodon, was randomised in the library.

**(b)** Anticodon stem loop sequences of the WT and evolved $tRNA^{Ala}_{CGA}$. Orange bases in the sequence of the evolved variant indicate positions that differ from the parental.

**(c)** Quantification of relative TCA and TCG decoding by the WT and evolved tRNA. Plasmids encoding each tRNA, as well as a negative control plasmid harbouring no tRNA unit in the same vector backbone, were transformed into reporter strains encoding sfGFP with either a TCG or TCA codon at position 3. The level of fluorescence measured corresponds to the efficacy of TCR decoding by the tRNA present; a high level of TCG decoding with a low level of TCA indicates a TCG-decoder that is both efficient and specific. Numbers reported represent fluorescence intensity ($\lambda_{ex}$: 485 nm; $\lambda_{em}$: 520 nm) normalised by absorbance at $OD_{600}$, calculated from three cultures for each tRNA/reporter combination.

**(d)** Competition assay between the wild type and evolved tRNAs in a $Syn61\Delta3(ev5)\text{-}ileS^{ref}$ genomic background. In each of three replicates, $Syn61\Delta3(ev5)\text{-}ileS^{ref}$ strains harbouring either the wild type or evolved tRNA were mixed in a ~1:1 ratio. Points indicate the proportion of reads corresponding to the evolved tRNA after population sequencing, normalised to time point 0 and presented on a $log_2$ scale.

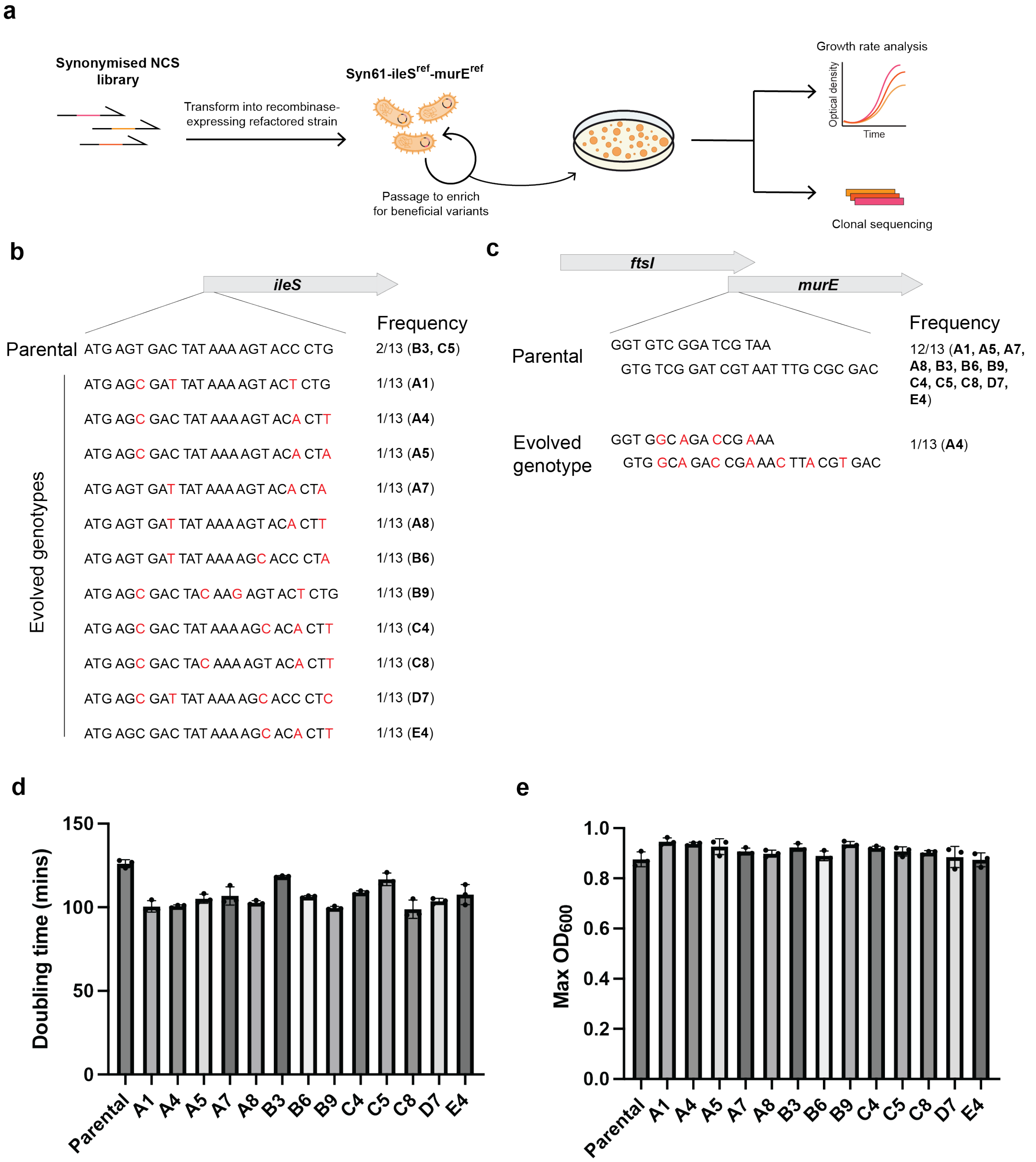


**Extended Data Fig. 8. Targeted adaptive evolution of the C6Δ3-murE$^{ref}$-ileS$^{ref}$ strain.**

**(a)** Schematic of the evolution process. C6Δ3-murE$^{ref}$-ileS$^{ref}$ cells expressing the CspRecT recombinase were transformed with a library of ssDNA oligonucleotides containing degenerate, synonymous sequences for the first 8 residues of *ileS* and *murE*. Following transformation, the cells were passaged to allow enrichment of beneficial genotypes. Genotype and phenotypes were then analysed at the clonal level.

**(b,c)** Genotypes found by next-generation DNA sequencing across 13 clones in the NCS of *ileS* (b) and *murE* (c). Bases that differ from the parental sequence are indicated in red.

**(d,e)** Growth comparison for the parental C6Δ3-murE$^{ref}$-ileS$^{ref}$ strain and strains isolated following evolution. All strains contained two plasmids for the expression of CspRecT and $tRNA^{Ala}_{CGA}$ and were grown in apramycin and hygromycin to maintain these during growth rate measurements. Doubling times (d) and maximum $OD_{600}$ (e) were calculated from the growth curves performed in triplicate. The mean is plotted and error bars represent the standard deviation from the mean.

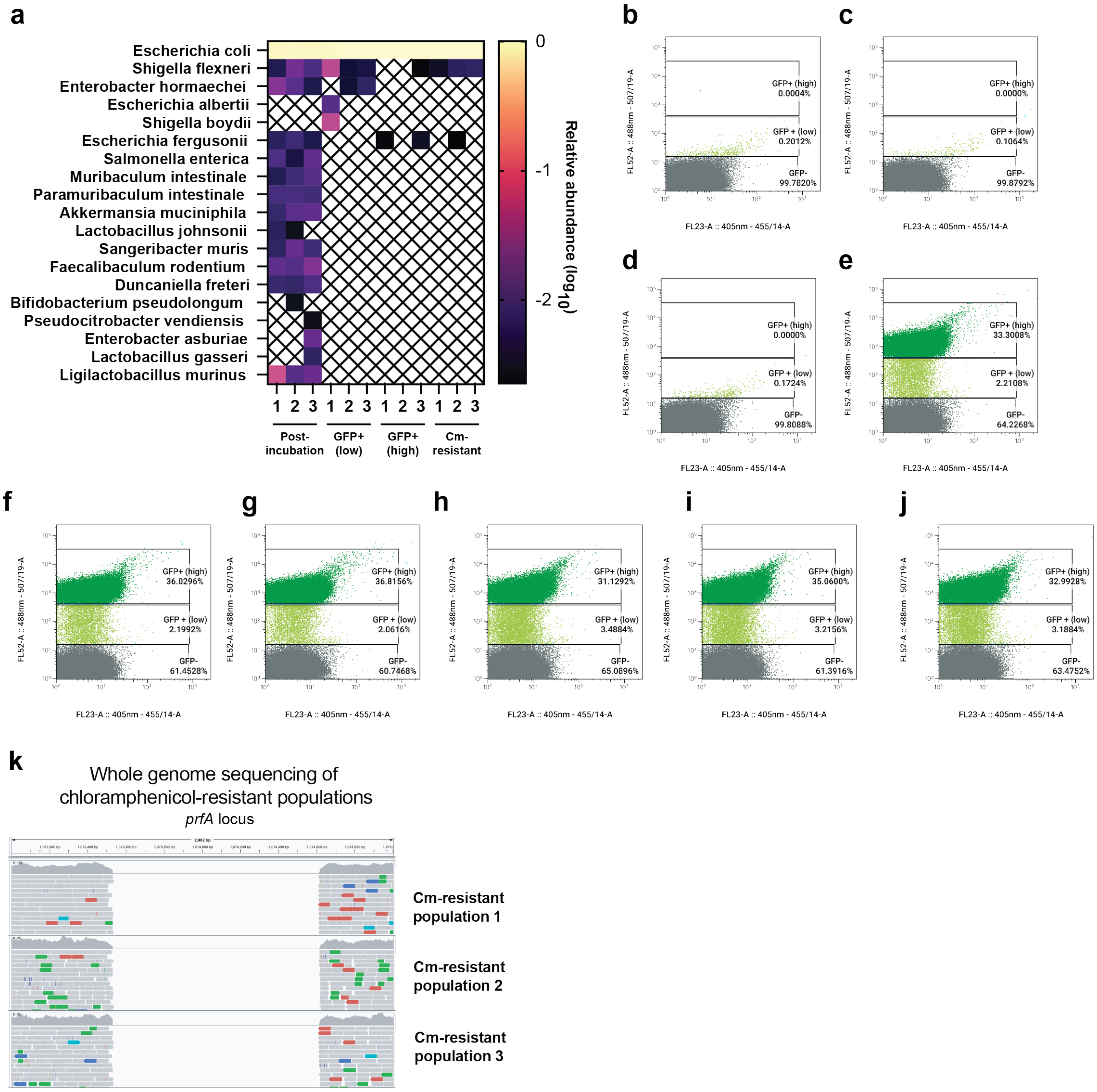


**Extended Data Fig. 9. FACS and 16S sequencing of mixed community from faecal pellets.**

**(a)** 16S taxonomic classification of communities incubated with both the donor strain and the refactored recipient. Samples were taken from each replicate either immediately following incubation, post-sorting for GFP-positive populations, or after incubation of post-conjugation populations on selective plates containing chloramphenicol.

**(b-j)** FACS analysis of faecal-pellet derived communities mixed with C6Δ3-$murE^{ref}$ (A-C), a WT donor containing $pBBR1\_Kan^{cc}\_sfGFP^{cc}\_CmR^{fef}\_oriT$ (D-F), or both (G-I). Dot plots represent individual events, with the inner boxes representing the three gates for: (i) the GFP negative population in gray, (ii) the low-expressing subset of the GFP positive population in light green, and (iii) the high-expressing subset of the GFP positive population in a darker green.

**(k)** Illumina-based next-generation sequencing was performed on DNA extracted from the chloramphenicol-resistant population. The data shows no reads aligning to the *prfA* locus of the *E. coli* genome, whereas the rest of the reads align to the C6Δ3-$murE^{ref}$ genome – this confirms that chloramphenicol-resistant populations are indeed only refactored C6Δ3 strains.

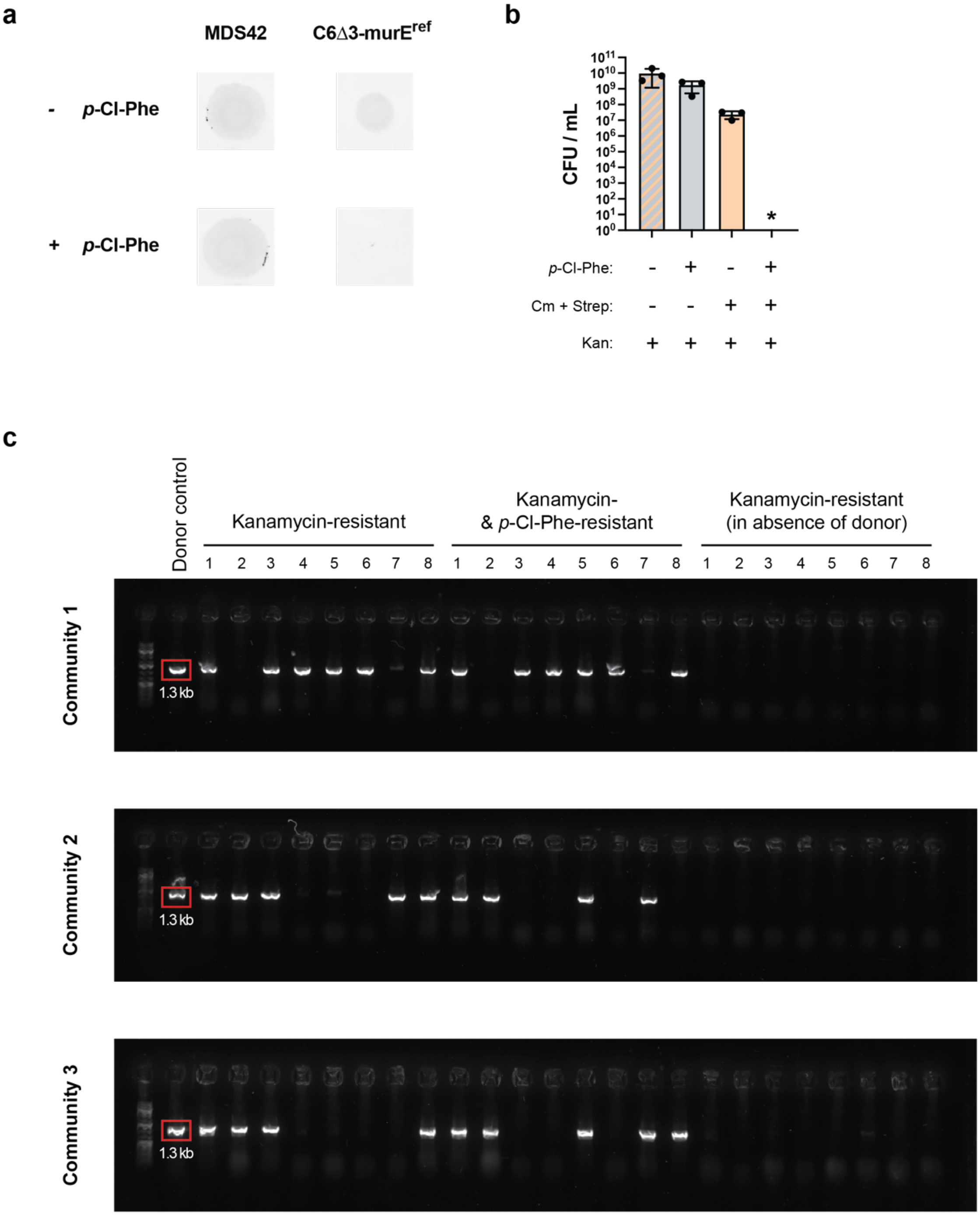


**Extended Data Fig. 10. *pheS** refactoring controls: death of refactored cells, but not WT cells, in the presence of *p*-Cl-Phe.**

**(a)** Functional assessment of the reassigned *pheS** gene in cells that use the WT genetic code (MDS42) and cells with a refactored genetic code where TCG codons are decoded as Alanine (C6Δ3-murE$^{ref}$). Cells containing the pBBR1_Kan$^{cc}$_pheS*$^{ref}$_oriT plasmid were spotted on kanamycin-containing agar plates in the presence or absence of *p*-Cl-Phe and incubated overnight. Growth of cells in the presence of *p*-Cl-Phe indicates that the *pheS** gene is non-functional.

**(b)** Quantification of populations resistant to different combinations of (counter-)selection agents following incubation of a faecal-derived community with a conjugative donor strain harbouring the pBBR1_Kan$^{cc}$_pheS*$^{ref}$_oriT plasmid. Chloramphenicol and streptomycin-resistant colonies correspond to C6Δ3-murE$^{ref}$ cells, which were spiked into the mixed community alongside the donor strain and harbour a plasmid encoding chloramphenicol resistance and a $tRNA^{Ala}_{CGA}$-$tRNA^{His}_{UGA}$ operon. Colony forming units per mL (CFU/mL) were calculated based on colony counts after spotting serial dilutions onto plates containing the indicated selection agents (see Methods for details). An asterisk indicates the absence of colonies at any dilution.

**(c)** Genotyping of kanamycin resistant colonies. Colony PCR with primers binding to the pBBR1_Kan$^{cc}$_pheS*$^{ref}$_oriT plasmid confirms that colonies arising from communities that were not incubated with a donor strain do not contain the plasmid. Meanwhile, 50-87.5% of colonies selected on kanamycin following incubation with the donor strain genotype positively for the plasmid, indicating that they are genuine transconjugants.

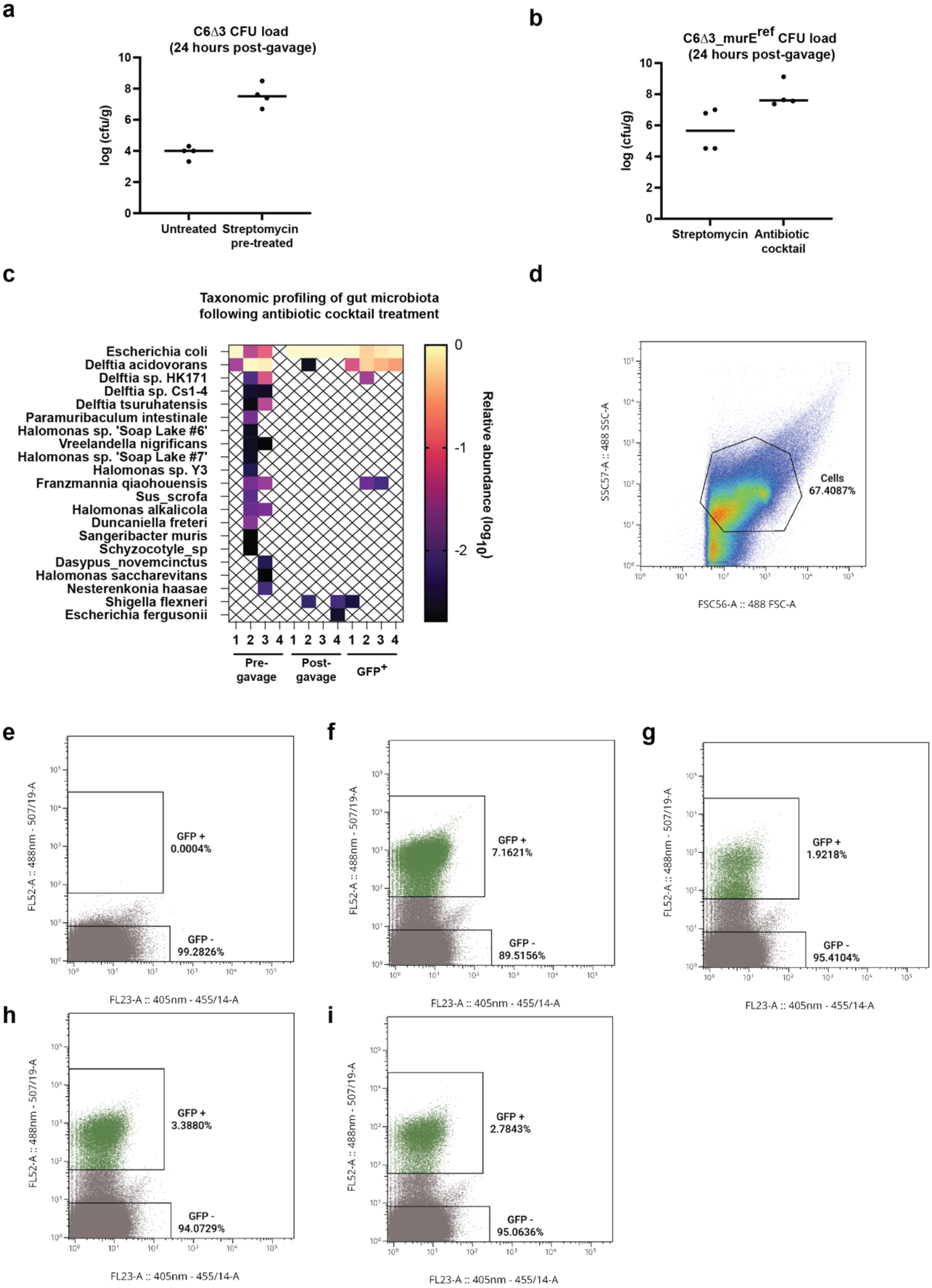


**Extended Data Fig. 11. Survival of synthetic *E. coli* in the mouse gut.**
**(a)** Survival of C6Δ3 24 hours after introduction by oral gavage into the gut of mice with and without pre-treatment using 0.5 g/L streptomycin. Colony forming units per gram of faecal matter (CFU/g) were calculated by counting colonies obtained by spreading resuspended faecal pellets in serial dilutions on chloramphenicol-containing 2xYT agar plates (input cells harboured a chloramphenicol resistance gene on a plasmid), and normalising by the input

mass of faecal sample. Points correspond to CFU/g calculated from individual mice, with the mean for each condition plotted as a horizontal line (n=4 mice per condition).

**(b)** Survival of $C6\Delta3\_murE^{ref}$ 24 hours after introduction by oral gavage into the gut of mice treated with either streptomycin for 24 hours streptomycin treatment or an antibiotic cocktail for seven days. Mice were also gavaged with WT donor *E. coli*, 2 hours after gavage with $C6\Delta3\_murE^{ref}$. Colony forming units per gram of faecal matter (CFU/g) were calculated by counting colonies obtained by spotting resuspended faecal pellets in serial dilutions on 2xYT agar plates containing hygromycin (input cells harboured a hygromycin resistance gene on a plasmid) and streptomycin, and normalising by the input mass of faecal sample. Points correspond to CFU/g calculated from individual mice, with the mean for each condition plotted as a horizontal line (n=4 mice per condition).

**(c)** Taxonomic classification by 16S rRNA profiling of bacterial members present in the gut microbiome of the mice treated with an antibiotic cocktail. Samples were taken from each replicate both pre- and post-gavage, as well as post-sorting for GFP-positive populations. A subset of this data is also presented in **Fig. 6d**.

**(d)** Flow cytometry plot of forward and side scatter of resuspended faecal pellets. Dots represent individual events, coloured to portray areas of high (red) and low (blue) density. The gate defines the population of cells used for GFP analysis in (e-i).

**(e-i)** FACS analysis of resuspended faecal pellets following antibiotic cocktail pre-treatment (e) or antibiotic cocktail pre-treatment and gavage with the WT donor (f-i). Dot plots represent individual events, with the inner boxes representing the gates for: (i) the GFP negative population in gray, and (ii) the high-expressing subset of the GFP positive population, collected for 16S profiling, in a dark green.

**Supplementary file 1. (separate file)**
Target genes for C6Δ3 evolution, summary of mutations in C6 and other clones

**Supplementary file 2. (separate file)**
Refactoring events with pTarg and BAC approaches, list of targeted refactored genes

**Supplementary file 3. (separate file)**
Refactored ileS donor with distal rK marker NGS summary

### Materials and Methods

#### Strains and media

The following *E. coli* strains were used in this work: MDS42 with a K43R mutation in *rpsL* to confer resistance to streptomycin[3,4], Syn61[5], Syn61Δ3(ev5)[2], and NEB 10-beta (New England Biolabs). *E. coli* were generally cultured in 2xYT liquid media or on 2xYT agar plates, except for experiments quantifying growth in minimal media, for which strains were instead grown in M9 media supplemented with 1 mM $MgSO_4$, 0.1 mM $CaCl_2$, 5 μM $Fe_2SO_4$, 0.3 mM Leucine, and one of the following carbon sources: glucose (0.2% or 2% wt/vol), galactose (0.2% wt/vol), and glycerol (0.4% wt/vol). For recovery following electroporation or conjugation, cells were grown in Super Optimal Broth (SOB), or Super Optimal Broth with Catabolite Repression (SOC) for targeted adaptive evolution (see “Targeted NCS adaptive evolution”). Where appropriate, media were additionally supplemented with the following antibiotics/reagents at the indicated concentrations: Chloramphenicol (20 μg/mL), Kanamycin (50 μg/mL), Gentamicin (20 μg/mL), Hygromycin (200 μg/mL), Apramycin (50 μg/mL), Nourseothricin (100 μg/mL), Spectinomycin (75 μg/mL), Streptomycin (100-2000 μg/mL), Tetracycline (5 μg/mL), 2,6-diaminopimelic acid (DAP; 300 μM), Sucrose (7.5% wt/vol), 4-chloro-DL-phenylalanine (*p*-Cl-Phe; 7.5 mM), L-arabinose (0.2-0.5% wt/vol).

*S. cerevisiae* BY4741 was used for the assembly of bacterial artificial chromosomes (BACs). YEP liquid or agar media was supplemented with 2% glucose for growth of BY4741 prior to transformation. To select for transformants that had taken up an URA3 marker, cells were grown in uracil-free media.

#### Plasmids for the expression of recombination machinery

To express the components required for lambda-red mediated recombination, the previously described ‘recoded helper’ plasmid, which expresses the lambda red operon and Cas9 under the control of an arabinose-inducible promoter and *aacC4* to confer apramycin resistance (4), was generally used. An alternative plasmid, which conferred resistance to spectinomycin in place of apramycin, was generated by HiFi assembly (New England Biolabs) to increase resistance marker flexibility for downstream experiments.

It has been shown that increased Cas9 expression can reduce bacterial escape from Cas9 cleavage-based negative selection[6]. Thus, we constructed an alternative plasmid, ‘recoded cc-helper’ (recoded constitutive Cas9 helper), where the coding sequences of λ Gam and Cas9 were separated by insertion of a terminator and a constitutive promoter. This was assembled using HiFi assembly (New England Biolabs) with the λ tL3 terminator and constitutive native *S. pyogenes* promoter amplified from pEcCas9[7] and remaining components amplified from the ‘recoded helper’ plasmid. The recoded cc-helper plasmid showed reduced escape rates during scarless integration of refactored codons onto the genome and was used for the majority of these experiments (**Fig. 3B-E**) (see “Genomic integration of individual refactored genes”). All cloning described here was performed in DH10B.

Other recombinases used in this study include: (i) CspRecT for the incorporation of short ssDNA oligonucleotides, which was encoded alongside a dominant negative MutL variant (E32K) on a previously described CloDF13-based plasmid (pFR156_CDFGm_pAra_CspRecT_MutL-E32K)[8,9], (ii) RecA for the incorporation of large dsDNA fragments excised from a BAC, which was encoded alongside Cas9 on a previously described CloDF13-based plasmid (pKW20_CDFApr_pAra_RecA_Cas9_tracrRNA)[9], and (iii) CspRecT for the incorporation of large dsDNA fragments excised from a BAC, which was encoded alongside Cas9 on a previously described CloDF13-based plasmid (pKW20_CDFApr_pAra_CspRecT_Cas9_tracrRNA)[9].

#### Plasmids for the expression of TCR-decoding tRNAs

To reassign TCR codons, we used previously described plasmids for the expression of TCG- and TCA-decoding tRNAs[10]. These were made up of (i) a transcriptional unit consisting of an *lpp* promoter, the reassigned tRNA or tRNA operon, and an *rrnC* terminator, (ii) a *pheS*-hygR* double selection cassette expressed under an EM7 promoter, and (iii) the pSC101 replication protein and origin of replication.

*pheS** refers to a gene encoding a mutant (T251A, A294G) phenylalanyl synthetase[11,12] which leads to toxic incorporation of *p*-Cl-Phe throughout the proteome when supplemented in media.

These plasmids were additionally used as templates for the cloning of alternative plasmids with either (i) a chloramphenicol resistance marker (*cat*) in place of the *pheS*-hygR* cassette, or (ii) an *oriT* sequence inserted between the tRNA transcriptional unit and the origin of replication. For the former, a recoded chloramphenicol marker was joined with the relevant tRNA transcriptional unit and pSC101 backbone amplified from the *pheS*-hygR*-containing template plasmids by HiFi assembly (New England Biolabs). For *oriT* sequence insertion, HiFi assembly was again used to combine the target plasmid, linearised by PCR, with annealed overlapping 85 nt ssDNA oligonucleotides containing the *oriT* sequence. Plasmids containing reassigned tRNAs were cloned in Syn61 or its derived strains.

#### Plasmids for selective horizontal gene transfer

To evaluate genetic code-based control of horizontal gene transfer, we adapted a previously described *oriT*-containing broad host range plasmid capable of transfer into and maintenance within a range of gut-inhabiting species[13]. For selective transfer of a reassigned antibiotic marker, we used HiFi assembly (New England Biolabs) to construct plasmid pBBR1_Kan$^{cc}$_sfGFP$^{cc}$_CmR$^{ref}$_oriT, which was made up of four components: (i) a broad host range pBBR1 origin, (ii) a code-compressed Kanamycin resistance cassette, (iii) a code-compressed sfGFP and a refactored chloramphenicol acetyltransferase (*cat*), both under the control of a broad host range *B. cellulosilyticus* promoter, and (iv) an *oriT* cassette for conjugation by RK2-based systems. To investigate selective depletion of a target strain, we used a similar plasmid, pBBR1_Kan$^{cc}$_pheS*$^{ref}$_oriT, where the sfGFP-chloramphenicol operon was replaced with a refactored *pheS** gene under the control of an EM7 promoter.

#### Preparation of electrocompetent cells

Overnight cultures were diluted 1:100 into 50-100 mL of prewarmed 2xYT medium with appropriate antibiotics and grown at 37 °C with shaking at 220 rpm. Once cultures reached $OD_{600}$ of 0.4-0.6, cells were harvested by centrifugation at room temperature for 10 minutes at 4000 *g*. After cell pellets were washed twice in water (first in 30 mL, then in 1 mL), they were resuspended in 300-1000 µL of 20% glycerol. 50-100 µL of cells were mixed with DNA and transferred to an electroporation cuvette (2 mm gap; SLS scientific) for electroporation using an Eporator (2500 V; Eppendorf).

#### Targeted NCS adaptive evolution

To identify fitness-improved variants of Syn61, mutagenic ssDNA oligonucleotides were designed to target the lagging strand of target genes (**Supplementary file 1**). Oligonucleotides were 94 bases long, with 35 bases of homology on each end surrounding an ATG start codon and degenerate, synonymised sequence for the second to seventh codons of the target gene. The oligos were modified with two phosphorothioate bonds at the 5’ end and were synthesised by Integrated DNA Technologies (IDT). Syn61 was transformed with pFR156_CDFGm_pAra_CspRecT_MutL-E32K, which carries CspRecT and MutL-E32K under the control of an arabinose-inducible promoter, as well as a gentamicin-resistance cassette[1,8]. An overnight culture was diluted 100-fold into 100 mL 2xYT with gentamicin. The diluted culture was grown at 37 °C with shaking until it reached an $OD_{600}$ of 0.2-0.3. To induce CspRecT and MutL-E32K expression, 0.5 g of L-arabinose was then added. After an hour of induction, cells were prepared for electroporation as described above (see “Preparation of electrocompetent cells”). A pool of synthetic oligos (16 µL at 500 µM) was electroporated into 50 µL of cells, which were then recovered in 1 mL SOC at 37 °C with shaking for an hour. They were then transferred to 4 mL of 2xYT supplemented with gentamicin for overnight growth at 37 °C with shaking. The next morning, they were diluted 1:200 into 100 mL 2xYT containing gentamicin. This 1:200 dilution was repeated every 12 hours for a total of 5 passages, after which the population was spread in serial dilutions on 2xYT agar containing gentamicin. Large colonies were inoculated into 500 µL 2xYT with gentamicin for overnight growth prior to doubling time analysis (see “Doubling time measurements”).

#### Doubling time measurements

Strains were inoculated into 500 μL of 2xYT media containing any relevant antibiotics. After overnight growth, cultures were diluted 1:200 into 200 μL of 2xYT with antibiotics (or M9 supplemented with a carbon source) in a Costar flat-bottom clear 96-well microplate. Cultures were grown at 37 °C with linear shaking in an Infinite 200 Pro plate reader (Tecan AG, Switzerland) and $OD_{600}$ measurements were taken every 5 min for 18-24 hours (or 48 hours for experiments measuring growth in minimal media). We used the AMIGA fitness analysis software [14] to calculate doubling times by fitting an exponential curve to independently grown biological replicates.

#### Illumina-based Next Generation Sequencing (NGS)

Genomic DNA was extracted using QuickExtract DNA Extraction solution (LGC Biosearch Technologies), according to manufacturer’s recommendations. A 10-fold dilution of this was used as input for library preparation using the NEBNext UltraExpress FS DNA Library Prep Kit (New England Biolabs) following manufacturer’s instructions at 3-fold reduced input volumes as described previously[9]. Library preparation was performed with assistance from an automated platform, comprised of a Biomek FXp (Beckman Coulter) with integrated thermocycler and fluorescence plate reader (Molecular Devices SpectraMAX I3), as described previously[2]. Paired-end sequencing of pooled libraries was carried out on an Illumina NextSeq2000 according to manufacturer’s instructions with either NextSeq2000 P1 (100 cycles) or P2 (100/200 cycles) reagent kits, utilizing XLEAP-SBS chemistry.

#### Genomic integration of double selection cassettes

To enable scarless gene deletions, as well as to create landing sites demarcating the start and end of genomic sections for replacement with exogenous DNA, double selection-cassettes were integrated into the genome. These cassettes contained one of the following positive selection markers: *kanR* (kanamycin resistance), *cat* (chloramphenicol resistance), *hygR* (hygromycin resistance), or *nrsR* (nourseothricin resistance). They also contained one of the following negative selection markers: *rpsL* (streptomycin sensitivity), *sacB* (sucrose sensitivity), or *pheS** (*p*-Cl-Phe sensitivity). Cassettes were amplified by PCR using primers which would introduce ~50 bp of homology to the genomic sequence flanking the target site.

The target strain was first transformed with a recoded lambda red helper plasmid. A single colony was then inoculated into 5 mL 2xYT medium containing the relevant antibiotic for maintenance of the helper plasmid (apramycin or spectinomycin). After overnight growth at 37 °C, the culture was diluted 100-fold into 100 mL fresh pre-warmed 2xYT media containing the same antibiotic. Once the culture reached $OD_{600}$ 0.2-0.3, L-arabinose was added at 0.5% wt/vol (w/v) to induce expression of the lambda red machinery. After an hour of induction, cells were prepared for electroporation as described above (“Preparation of electrocompetent cells”). 50 μL of cells were electroporated with ~1 μg of PCR product and recovered in 4 mL SOB for an hour. Cells were then diluted into 50-100 mL of 2xYT containing apramycin or spectinomycin. Once the culture reached $OD_{600}$ >0.3, cells were spun down and plated on serial dilutions on 2xYT agar plates supplemented with apramycin or spectinomycin, in addition to the antibiotic selecting for the positive selection marker of the cassette. Following overnight incubation of the plates at 37 °C, colonies were re-streaked onto plates supplemented with the same antibiotics. Colony PCR of re-streaked colonies with primers flanking the target locus was used to confirm integration, with an increase in PCR product size compared to a pre-integration control indicating successful integration. Integration was further verified by phenotyping, where colonies were resuspended in water and spotted onto the 2xYT agar plates containing the (counter-)selection agents to confirm intended resistance and sensitivity.

#### Deletion of *serU*, *serT*, and *prfA*

We performed sequential scarless deletions in C6 of *serU, serT* and *prfA*, in that order. As described previously[2], each deletion involved two lambda-red mediated recombination events: the first to replace the target gene with a dual selection cassette, and the second to remove the selection marker for a scarless deletion. The plasmid used for expression of components needed for lambda-red mediated recombination is the ‘recoded helper’ plasmid described previously[2]. For all deletions, a recoded version of the *rpsL-kanR* selection marker cassette was used. The cassette was amplified by PCR using primers containing 50 bp of homology to the genome sequence flanking the relevant target genes. Repair templates were amplified from existing Syn61Δ3 strains.

Prior to the first recombination, the recoded helper plasmid was transformed into C6. For each deletion, the *rpsL-kanR* cassette was first integrated at the target locus as described in “Genomic integration of double selection cassettes”, selecting on kanamycin. For the subsequent removal of the cassette, lambda red recombination was performed in a similar manner to integration; induced cells were electroporated with PCR product containing the repair template rather than the double-selection cassette, and selection plates were supplemented with 2 mg/mL streptomycin instead of kanamycin. Sanger sequencing was performed on a colony PCR product, generated using primers flanking the target locus, to confirm clean target gene deletion. After all three deletions were performed, the final strain was additionally analysed by NGS (see “Illumina-based Next Generation Sequencing”).

During the deletion process, we found that manipulation of C6 Δ*serU* Δ*serT::rpsL-kanR* consistently resulted in a UGC to UGA mutation in the anticodon of one of the genome-encoded *alaTUV* alanyl tRNA genes. To enable straightforward downstream reassignment of the TCA codon to alternative amino acids, we therefore transformed a plasmid encoding $tRNA^{Ala}_{UGA}$ into C6Δ*serU* before proceeding with the *serT* and *prfA* deletions. For refactored strains generated in this study, we then reassigned the TCA codon to histidine upon transformation of a tRNA plasmid encoding $tRNA^{His}_{UGA}$[10].

#### Gene recoding and refactoring

Where necessary for expression in strains lacking *serU, serT* and *prfA*, protein coding sequences were compressed to remove TCG, TCA, and TAG codons using a previously described python script[5]. The same script was also adapted to replace GCN codons in coding sequences with TCG for the generation of refactored gene sequences.

#### Genomic integration of individual refactored genes

To identify genes to target for refactoring, the impact of alanine to serine mutations on protein stability was investigated for a subset of essential genes distributed across the genome (**Supplementary file 2**). For each gene, the predicted difference in free energy of unfolding between the WT sequence and a mutant (ΔΔG, measured in kcal/mol) was calculated for all possible single amino acid mutations using CUPSAT with default settings[15]. The resulting data were then filtered manually to quantify alanine to serine mutations with a predicted ΔΔG more negative than -5 kcal/mol. We then examined the CRISPRi-derived fitness coefficient [16] for each gene and chose a spread of high, low, and intermediate values to initially determine target sites for integration experiments.

For scarless integration of refactored codons into individual essential genes on the genome, we used an approach combining lambda-red recombination and Cas9-based negative selection[17]. The refactored sequence for each target gene was synthesised as a linear dsDNA fragment with 50 bp of homology to the flanking genome regions (Twist Bioscience). For each gene, three guide RNA (gRNA) plasmids were designed. All gRNA plasmids were based on the pTarget plasmid[17] and expressed a spectinomycin resistance cassette. One of these plasmids would harbour two spacers to target two regions of the gene, and each of the other plasmids contained one of these spacers. Spacers were designed such that either the protospacer or the protospacer adjacent motif would be disrupted by integration of TCG in place of a GCN codon.

Target C6Δ3 and Syn61Δ3(ev5) strains expressed $tRNA^{Ala}_{CGA}$ encoded on a plasmid that additionally conferred resistance to either chloramphenicol (C6Δ3) or hygromycin (Syn61Δ3(ev5)). For initial experiments (**Fig. 2C, 3F, Extended Data Fig. 2A**), we transformed these cells with the previously described ‘recoded helper’ plasmid[2], while later experiments (**Fig. 3B-E**) used the ‘recoded cc-helper’ plasmid to reduce escape.

Colonies were inoculated into 5 mL of 2xYT containing apramycin for maintenance of the helper plasmid, as well as either chloramphenicol (for experiments in C6Δ3) or hygromycin (for experiments in Syn61Δ3(ev5)) to maintain the plasmid expressing $tRNA^{Ala}_{CGA}$. After overnight growth, the culture was diluted 1:100 into 100 mL of 2xYT containing the same antibiotics. Cultures were grown with shaking at 37 °C until $OD_{600}$ 0.2-0.3, at which point 0.5 g of L-arabinose was added. After an hour of arabinose induction, cells were made electrocompetent as described above (“Preparation of electrocompetent cells”). 50 μL of cells were mixed with 2 μL of gRNA plasmid and 6 μL (0.5-2 μg) of purified PCR product containing the refactored gene sequence and transferred to an electroporation cuvette. Following electroporation, cells were recovered in 4 mL SOB before being transferred to 100 mL 2xYT supplemented with apramycin and either chloramphenicol or hygromycin. After overnight outgrowth, cells were harvested by centrifugation and plated in serial dilutions on 2xYT agar containing spectinomycin and 0.2% L-arabinose, as well as apramycin and either chloramphenicol or hygromycin. Between 8 and 16 colonies were genotyped using primers flanking the target gene and subsequently analysed by Sanger sequencing (Source Genomics). Where Sanger sequencing confirmed integration of synthetic DNA, clones were further analysed by NGS (see “Illumina-based Next Generation Sequencing”).

#### Conjugative import of tRNA plasmids

To investigate the phenotypic effects of genomic-code locking, we constructed a Syn61-derived donor strain with a genomically integrated double selection *sacB-nrsR* cassette. Into this strain, we electroporated a non-self-transmissible recoded RK2 F-plasmid, which we adapted from previous studies[10] by lambda-red integration of an *aprR* cassette (in place of the *cat* cassette), as well as integration of a blasticidin marker to remove the *oriT* sequence. Subsequently, the strain was transformed with an *oriT*-containing pSC101 plasmid expressing a *pheS*-hygR* dual selection cassette and either $tRNA^{Ser}_{UGA}$ or a $tRNA^{Ala}_{CGA}$-$tRNA^{His}_{UGA}$ operon.

Recipient strains were derived from C6Δ3 and C6Δ3_mur$E^{ref}$, both of which harboured a pSC101-based plasmid conferring chloramphenicol resistance and expressing the $tRNA^{Ala}_{CGA}$-$tRNA^{His}_{UGA}$ operon. To facilitate downstream selection of transconjugants, a double selection *rpsL-kanR* cassette was integrated in their genome.

A day prior to conjugation, all donor and recipient strains were inoculated into 5 mL 2xYT with the appropriate antibiotics (apramycin, nourseothricin and hygromycin for donors; kanamycin and chloramphenicol for recipients). After overnight growth, cells were spun down and washed three times in 1 mL PBS. Donor and recipient cells were then mixed in a 4:1 ratio for a total of ~5 x $10^9$ cells. The mixture was centrifuged at 7000 *g* for 1 minute and the supernatant was discarded. The pellet was then resuspended in a minimal volume of PBS (~20 μL) and spotted onto cut cellulose acetate filter membranes (Sartorius, 0.45 μm, Type 11106) placed on 2xYT agar plates. The conjugation plates were incubated at 37 °C for an hour and cells were then washed from the filter membrane into 4 mL SOB. Following an hour of outgrowth, serial dilutions of the cells were spotted and spread onto selective 2xYT agar plates for quantification of donor (hygromycin), recipient (sucrose and kanamycin), and transconjugant (kanamycin, hygromycin, and sucrose) populations.

#### BAC design and assembly

We constructed a bacterial artificial chromosome (BAC) with the machinery required for propagation in both yeast and *E. coli*, recoding the components required in *E. coli* to allow maintenance in code compressed or refactored Syn61 strains. The BAC additionally contained ~20 kb of synthetic DNA, encoding the refactored *dcw* sequence, flanked by a Cas9 cut site, 3 χ-sites, and 3 kb of homology to the genome on both the 5’ and 3’ ends. The Cas9 cut sites were targeted by universal spacer cassettes[1], which were incorporated into the BAC backbone. The 3’ end also contained a recoded *sacB-cmR* cassette between the synthetic DNA and genome homology to allow for selection of recombinants.

The BAC design was split into 5-9 kb pieces, each of which was amplified by PCR and contained 80-200 bp of homology to adjacent pieces. Synthetic DNA for the refactored *dcw* sequence was obtained from a commercial vendor (Twist Biosciences) as linear DNA and amplified by PCR to procure sufficient material for yeast assembly. The 3-kb homology regions were amplified from the Syn61Δ3(ev5) genome, and recoded BAC backbone pieces were obtained from a commercial vendor. The yeast artificial chromosome (YAC) origin and URA marker were amplified as separate pieces, both from a previously assembled BAC[9].

The BAC was assembled by homologous recombination in *S. cerevisiae* BY4741 cells, as described previously[18]. Briefly, BY4741 spheroplasts were generated by zymolyase treatment and a DNA mixture containing 30-50 fmol of each piece was delivered into spheroplasts by PEG-mediated transformation. Successfully transformed spheroplasts were selected for on ΔURA plates. After 3 days of incubation at 30 °C, yeast colonies were inoculated into liquid media for total nucleic extraction using a previously described adaptation of the Zymo Yeast Extract Kit[9]. Single yeast colonies were inoculated into 500 μL of YM4/2% glucose/ΔURA media into individual wells of 1.2 mL 96-well plates (AB-1127) and incubated overnight at 30 °C while shaking at 700 rpm. We then spun down overnight cultures and digested them with 3.5 μL of zymolyase mixed with 80 μL of YD digestion buffer (Zymo Research). Following 30-60 minutes of digestion at 37 °C while shaking at 700 rpm, DNA was isolated by AMPure Bead (Beckman Coulter) purification following the manufacturer’s recommended protocol and eluting with 50 μL of water. The sequence of the assembled BAC was then determined by next-generation sequencing (see “Illumina-based Next Generation Sequencing”).

For sequence-verified clones, yeast extracts were electroporated into NEB 10-beta electrocompetent cells (New England Biolabs), and transformants were selected on 2xYT agar plates supplemented with chloramphenicol. The resulting colonies were assessed by colony PCR to confirm BAC transformation. Correctly genotyping clones were grown up in 5 mL of 2xYT supplemented with chloramphenicol, and the BAC was then isolated using an isopropanol precipitation-based protocol. For this, overnight cultures were spun down and lysed using a miniprep kit (Qiagen). DNA was then precipitated from the resulting supernatant with isopropanol and washed with 70% ethanol prior to resuspension in 80 μL of water.

#### Genomic integration of BAC-encoded refactored genes

BACs harbouring genes with the GCN to TCG refactored genetic code were integrated genomically using a RecA- or RecT-based recombination method[9]. Into a Syn61Δ3(ev5) strain expressing $tRNA^{Ala}_{CGA}$ on a plasmid with a *pheS*-hygR* selection marker, an *rpsL-kanR* double selection cassette was first genomically integrated using lambda-red recombination (as described in “Genomic integration of double selection cassettes”) into three distinct locations across the *dcw* cluster to generate three ‘landing site’ strains. Each landing site strain was then transformed sequentially with the pKW20_CDFApr_pAra_RecA_Cas9_tracrRNA and then the BAC. Colonies containing both the BAC and pKW20_CDFApr_pAra_RecA_Cas9_tracrRNA were inoculated into 5 mL 2xYT media supplemented with hygromycin, kanamycin, apramycin, chloramphenicol, and 2% glucose. After overnight growth, they were diluted 1:100 into 2 mL 2xYT media containing hygromycin, apramycin, and 0.2% arabinose. Once cells reached $OD_{600}$ 0.5-1.0, they were spun down and spread or spotted in serial dilutions onto 2xYT agar plates supplemented with hygromycin, apramycin, and 2 mg/mL streptomycin.

An additional landing site strain was constructed, through integration of an *rpsL-kanR* cassette at a fourth site in the *dcw* cluster. This strain was used for comparison of RecA- and RecT-mediated recombination approaches. As before, the landing site strain was transformed with the recombination plasmid (either pKW20_CDFApr_pAra_RecA_Cas9_tracrRNA or pKW20_CDFApr_pAra_CspRecT_Cas9_tracrRNA), followed by transformation with the BAC. Colonies containing both the BAC and the recombination plasmid were inoculated into 5 mL 2xYT media supplemented with hygromycin, kanamycin, apramycin, chloramphenicol, and 2% glucose. After overnight growth, recombination was induced by diluting the culture 1:100 into 2 mL 2xYT media containing hygromycin, apramycin, and 0.2% arabinose. Upon reaching $OD_{600}$ 0.5-1.0, the culture was spun down and spread or spotted in serial dilutions onto 2xYT agar plates supplemented with hygromycin, apramycin, and 2 mg/mL streptomycin.

For the most upstream landing site, which was positioned just upstream of the first gene of the *dcw* cluster, an altered protocol was also applied to encourage integration across the full region. As before, the landing site strain containing the BAC and pKW20_CDFApr_pAra_RecA_Cas9_tracrRNA was inoculated in 5 mL of 2xYT containing hygromycin, kanamycin, apramycin, chloramphenicol, and 2% glucose. After overnight growth, cells were spun down and resuspended in 200 mL of 2xYT supplemented with hygromycin, apramycin, chloramphenicol, and 0.5% L-arabinose. The culture was grown at 37 °C at 220 rpm until the $OD_{600}$ reached 0.3, after which the cells were pelleted and resuspended in 500 mL of 2xYT containing hygromycin, apramycin, chloramphenicol. Once the culture reached $OD_{600}$ ~0.5, the cells were harvested by centrifugation and spread in serial dilutions on 2xYT agar supplemented with hygromycin, apramycin, chloramphenicol and 2 mg/mL streptomycin.

For all integration experiments, the plates were incubated at 37 °C for 16-36 hours, after which colonies of a range of sizes were resuspended in 30 µL of water. 3 µL of this cell suspension was spotted onto Kanamycin to confirm loss of the genomic marker at the landing site. The remaining cell suspension was inoculated into 500 µL 2xYT containing hygromycin, apramycin, and streptomycin. After overnight growth, cultures were diluted into fresh media for growth analysis (see “Doubling time measurements”), and genomic DNA was extracted from remaining culture using QuickExtract DNA Extraction solution (LGC Biosearch Technologies) according to manufacturer instructions for downstream genome sequencing by NGS (see “Illumina-based Next Generation Sequencing (NGS)”).

Following sequencing, reads were first aligned to a reference map of the BAC and visualised on Integrated Genome Viewer (IGV) to confirm loss of the BAC backbone. Reads were then aligned to the refactored *dcw* sequence, and the resulting binary alignment map (BAM) files were analysed using a python script, adapted from a previously described ‘recoding landscape’ script[9]. This script used a GenBank file containing a map of the refactored *dcw* sequence, with the positions of all TCG codons annotated, and scanned through each BAM file to calculate the proportion of reads containing a TCG at each of these position. It then creates a summary table of position and proportion of refactored reads for each clone, as well as a compiled summary across clones. The compiled data were then visualised in GraphPad Prism.

#### Tandem mass spectrometry (MS/MS) of tryptic peptides containing refactored codons

To assess the fidelity of codon reassignment in refactored strains, we subjected the C6Δ3 strain harbouring refactored *murE* and *ileS* genes to liquid chromatography mass spectrometric analyses. Briefly, we harvested cell pellets from refactored Syn61-C6Δ3 strains growing in exponential phase prior to subjecting them to trypsin digestion. 100 million cells per tube were collected and washed with 150 mM Tris-HCl pH 7.4 buffer. To prepare for trypsin digestion, cells were resuspended in 150 µL of 25 mM ammonium bicarbonate and sonicated at 30% amplitude for 1 min 30 seconds (20 seconds on, 10 seconds off). Protein content was estimated with a Pierce™ Coomassie Plus (Bradford) Assay Kit, and for each sample a total of 2 µg of protein was diluted into 100 µL of 24 mM ammonium bicarbonate. Following the addition of RapiGest to a final concentration of 0.1%, protein normalized lysates were reduced with 4 mM DTT (60 °C incubation for 10 min) and alkylated with 14 mM iodoacetamide (room temperature incubation for 45 min in the dark). For an in-solution trypsin digestion, we added trypsin (Promega, UK) in a 50:1 protein:trypsin ratio followed by incubation overnight (12-16 hours) at 37 °C. Samples were then acidified with 1% TFA, incubated for 45 minutes at 37 °C, and centrifuged at 13000 rpm for 15 min at 4 °C. The supernatant was then taken (~15 µL) for desalting using a C18 tip. Peptides were eluted with a 70% acetonitrile solution containing 25% water and 0.1% formic acid, and a SpeedVac was used to remove acetonitrile. Following the resuspension of peptides into 40 µL of 0.1% formic acid with 3% acetonitrile, we then injected 2 µL per sample analyzed into a nano-scale capillary LC-MS/MS with an Neo HPLC (ThermoScientific, USA) set to a flowrate of 300 nL/min. We trapped peptides on a C18 PepMap100 5 µm, 100 µm × 20 mm nanoViper column (ThermoScientific, USA) prior to sample resolution on an Aurora Ultimate 1.7 µm, 75 µm × 25 cm C18 column (IonOpticks).

Peptides were eluted on a 90 minute gradient of acetonitrile, and the analytical column outlet was directly interfaced using a nano-flow electrospray ionization source, with a hybrid linear quadrupole ion trap mass spectrometer (Orbitrap Ascent, ThermoScientific, USA). For data-dependent analysis, we used a resolution of 60,000 for the full MS spectrum followed by twelve MS/MS. We collected MS spectra over a *m*/*z* range of 300–1,800. Raw data were imported and processed in Proteome Discoverer v3.2 (ThermoScientific, USA), with the mass spectra submitted to a database search using Chimerys against an *E. coli* protein database (UniProt KB). Finally, we used the proteomics software Proteome Discoverer v3.2 (ThermoScientific, USA) to visualize the fragmented spectra.

#### Conjugative assembly to combine refactored synthetic genomes and test for bidirectional genetic isolation of genomic sequences

To combine distinct sections of genome from strains which harboured different refactored genes, we adapted a conjugative assembly approach which transfers genomic DNA from a donor strain into a recipient strain. Following the transfer of donor genomic DNA into a recipient strain with a compatible genetic code (e.g. refactored donor and refactored recipient), *recBCD*-mediated recombination integrates incoming donor DNA to yield a transconjugant, chimeric genome[19,20]. We first prepared refactored donor strains by integrating an RK2 *oriT* cassette (*pheS*-nrsR-oriT*) upstream of the synthetic region to be transferred (**Extended Data Figs. 5, 6**). To select for full-length transfer of synthetic DNA, we then integrated a double-selection cassette downstream of the refactored gene of interest. As a final step to prepare refactored strains as conjugative donors, we electroporated a recoded RK2 F-plasmid, which we adapted from previous studies[10] by lambda-red integration an *aprR* cassette (in place of the *cat* cassette) to enable compatibility with our resistance marker setup for conjugative assembly experiments. In parallel for recipient strains, we integrated a *pheS*-hygR* double selection cassette in a genomic locus downstream of the *oriT* locus in the donor strain – this enables a recoded stretch of homology to the region to be transferred (**Extended Data Fig. 5**). Homology regions between refactored donor and refactored recipient were at least 180 kb. To provide a selective handle to recipient strains, we electroporated a plasmid encoding for a spectinomycin resistance marker (*specR*) or a chloramphenicol resistance marker (*cat*). To initiate conjugation, we prepared 20 mL of overnight cultures of recipient and donor strains with the relevant antibiotics provided (e.g. kanamycin and apramycin for the donor, and hygromycin and spectinomycin for the recipient). Following growth overnight in a 37 °C incubator while shaking at 200 rpm, we then washed cultures twice with PBS and mixed them at a 2:1 donor:recipient ratio. After a brief centrifugation step for 1 minute at 5000 g, the cell pellet was resuspended in a minimal volume of residual PBS (~20 µL) and spotted onto cellulose acetate filter membranes (Sartorius) laying on a 2xYT agar plate. After allowing the pellet to dry at room temperature, we incubated conjugations for 5-10 minutes at 37 °C and then recovered membrane-bound cells by vortexing in 20 mL of SOB. The SOB recovery was grown at 37 °C while shaking at 200 rpm for 3-4 hours, followed by collecting the cell pellet via centrifugation. To select for transconjugants, we plated serial dilutions of recovered cells on 2xYT agar plates supplemented with the relevant antibiotics. For generating the *ileS* + *murE* refactored transconjugant strain, this included selection for the marker plasmid in the recipient strain, for the positive marker downstream of the synthetic region transferred from the donor strain, and against the negative marker downstream of the homology region in the recipient. To enable the calculation of conjugation efficiencies, we also plated recovered cells onto recipient-only selective conditions. After incubating plates for 24 hours at 37 °C, we then counted colonies that grew in transconjugant selective conditions prior to analysis by phenotyping for marker swaps and genotyping by NGS.

#### tRNA evolution

To enable both expression and selection of tRNA variants using a single plasmid, we constructed a plasmid consisting of 4 components: (i) a code-compressed kanamycin resistance marker, (ii) a refactored chloramphenicol resistance marker where all 15 GCN codons were replaced with TCG, (iii) the same tRNA transcriptional unit present in other tRNA constructs, encoding $tRNA^{Ala}_{CGA}$, and (iv) the pSC101 replication protein and origin of replication. The code-compressed kanamycin marker was used for efficient library cloning without bias relating to activity of the variants, while the refactored chloramphenicol marker enabled subsequent selection for active variants.

Libraries were generated by amplifying the template plasmid using a pair of primers containing 12 degenerate bases (6 directly upstream of the anticodon, and 6 directly downstream). The primers also contained a SapI digestion site. Following PCR with PrimeStar MAX (Takara), the product was digested with DpnI (New England Biolabs) for two hours to remove the template plasmid. The resulting product was purified with a QIAQuick PCR purification kit (Qiagen), and digested with SapI in rCutSmart (New England Biolabs) buffer for another two hours. After another purification, the digested DNA was mixed with T4 DNA ligase (New England Biolabs) at 10 ng/µL in six 100 µL reactions. Following overnight incubation at 18 °C, the ligation mixture was purified using Monarch® Spin PCR & DNA Cleanup Kit (New England Biolabs). For each of ten transformations, 500 ng of purified ligation product was mixed with 100 µL of electrocompetent Syn61Δ3(ev5) cells. Following electroporation, cells were recovered in 1 mL SOB for an hour before the 10 transformations were pooled together and transferred to 1 L 2xYT supplemented with kanamycin. The pooled cells were also spread in serial dilutions on 2xYT agar plates supplemented with kanamycin to confirm transformation efficiency $>10^8$ colony forming units (cfu) (theoretical library size was ~1.6 $x10^7$).

After 20 hours of outgrowth in kanamycin, the culture was plated in serial dilutions onto $25 \times 25$ $cm^2$ 2xYT agar plates containing chloramphenicol to select active tRNA sequences. This yielded ~300 colonies at a 1000-fold dilution, indicating that roughly 1 in $10^4$ library members encoded an active variant. Colonies were scraped from the undiluted plate into 50 mL water, and plasmid DNA was extracted using a miniprep kit (Qiagen).

For the second round of selection, ~1 µg of this extracted library was transformed into 100 µL of electrocompetent Syn61Δ3(ev5)-$ileS^{ref}$ cells. After an hour of outgrowth in 1 mL SOB, cells were transferred to 100 mL 2xYT supplemented with kanamycin. Cells were also plated on 2xYT containing kanamycin in serial dilutions to quantify transformation efficiency, which was $>10^6$ cfu. After overnight growth (~16 hours), cells were diluted 1:100 into 100 mL fresh 2xYT with kanamycin, also supplemented with *p*-Cl-Phe to select against the tRNA plasmid already present in the Syn61Δ3(ev5)-$ileS^{ref}$ strain. This was repeated daily for a total of five passages. After the initial overnight growth, as well as after passage 2 and passage 5, PCR was done on the population using primers flanking the plasmid tRNA transcriptional unit. The amplicon was sequenced using Nanopore sequencing (Source Genomics), and reads were aligned to a map of the plasmid using the EPI2ME Alignment workflow[21]. The output BAM files were used to count genotypes with a custom python script.

To validate the activity of the identified variant (era-$tRNA^{Ala}_{CGA}$) in a fresh strain, the evolved population was plated and the plasmid containing the variant was extracted following overnight growth of a single colony. This plasmid, alongside an equivalent plasmid encoding the parental $tRNA^{Ala}_{CGA}$, was transformed into Syn61Δ3(ev5)-$ileS^{ref}$. Both strains were passaged and plated on *p*-Cl-Phe to cure the tRNA plasmid already in the strain. Strains containing the parental and evolved variants were then mixed in a 1:1 ratio, and ~4 x $10^7$ cells were diluted into 4 mL 2xYT containing kanamycin. This culture was diluted 100-fold into fresh media daily, and amplicon sequencing of the population was performed every other day to quantify the relative abundance of genotypes as described above.

To screen for undesired TCA-decoding activity in this variant, plasmids containing the evolved variant, the parental $tRNA^{Ala}_{CGA}$ or no tRNA, were transformed into Syn61Δ3(ev5) strains. The strains already harboured a plasmid encoding apramycin resistance and an arabinose-inducible sfGFP reporter with either TCG or TCA at the third codon[2]. Single colonies were inoculated into 500 µL 2xYT supplemented with apramycin, kanamycin, and 0.2% arabinose and grown with shaking at 37 °C. After overnight growth, cells were harvested by centrifugation and resuspended in 150 µL PBS. 100 µL of resuspended cells was transferred into a Costar flat-bottom clear 96-well microplate. Absorbance at $OD_{600}$ and GFP fluorescence intensity ($\lambda_{ex}$: 485 nm; $\lambda_{em}$: 520 nm) were measured on a PHERAstar FS plate reader (BMG LABTECH) (gain setting of 0, focal adjustment of 0 mm).

For evaluation of the fitness impact of this evolved variant in a refactored strain with a growth defect, we cloned a plasmid containing a chloramphenicol plasmid and an era-$tRNA^{Ala}_{CGA}$-$tRNA^{His}_{UGA}$ operon.

This plasmid was transformed into the $C6\Delta3\text{-ileS}^{ref}\text{-murE}^{ref}$ transconjugant strain, as well as an equivalent plasmid with the parental operon. After curing of the tRNA plasmid already present in the strain, by passaging in *p*-Cl-Phe, the strains were subject to growth rate analysis as described in “Doubling time measurements”.

#### Isolation of live mouse gut bacteria

Fresh faecal pellets were collected from C57BL/6 Ola mice and transferred to pre-weighed 1.5 mL microcentrifuge tubes. 250 µl of PBS was added to pellets, followed by mechanical disruption using a pipette tip. A further 750 µl of PBS was then added to the disrupted pellets, followed by vortex mixing for 15 s at medium speed and centrifugation at 100 *g* for 30 s at room temperature. 750 µL of supernatant was transferred to a new tube, and the process of PBS addition, vortexing, centrifugation, and supernatant recovery was repeated a further three times. The resulting 3 mL of isolated cells were pelleted by centrifugation at 4,000 *g* for 10 min at room temperature, the supernatant was discarded. Cells were finally resuspended in a volume of PBS equivalent to 1/100x the weight of the initial pellet (i.e., 1 mL for 100 mg).

#### Selective horizontal gene transfer *in vitro* with faecal pellet-derived communities

For efficient conjugation into a mixed community, a donor strain was derived from S17, which contains a genomically-encoded IncPα-family RP4 conjugation system[22]. To convert the strain into a DAP auxotroph, we genomically integrated a TagBFP-NrsR cassette at the *asd* locus, generating a strain termed $S17^{\Delta asd::BFP\text{-}nrsR}$. This strain was transformed with the $\text{pBBR1\_Kan}^{cc}\text{\_sfGFP}^{cc}\text{\_CmR}^{ref}\text{\_oriT}$ plasmid. The refactored recipient strain used in these experiments was $C6\Delta3\text{-murE}^{ref}$, which harboured a *pheS*-hygR* cassette on a plasmid expressing $tRNA^{Ala}_{CGA}$-$tRNA^{His}_{UGA}$.

The day before the experiment, strains to be spiked into the community were inoculated into 5 mL of 2xYT supplemented with the relevant antibiotics (kanamycin, spectinomycin and nourseothricin, as well 2,6-diaminopimelic acid (DAP), for the donor; hygromycin for the refactored recipient) and grown overnight at 37 °C with shaking at 220 rpm. The overnight culture was then spun down and washed three times in PBS before final resuspension in 1 mL PBS. For each replicate, faecal pellets from 1-3 mice were pooled together to generate an input >150 mg, from which bacterial communities were isolated (see “Isolation of live mouse gut bacteria”). 500 µL of resuspended faecal pellet was mixed with 1.5-2 x $10^9$ cells of donor and/or refactored recipient. The mixture was centrifuged at 7000 *g* for 1 minute and the supernatant was discarded. The pellet was then resuspended in a minimal volume of PBS (~20 µL) and spotted onto cut cellulose acetate filter membranes (Sartorius, 0.45 µm, Type 11106) placed on 2xYT agar plates supplemented with DAP. The conjugation plates were incubated at 37 °C for 16 hours and cells were then washed from the filter membrane into 5 mL PBS. Serial dilutions of the cells were then spotted and spread onto selective 2xYT agar plates. The cell suspension was additionally diluted 20-fold for analysis by flow cytometry (see “Flow cytometry and FACS measurements”).

#### Selective strain depletion

To investigate targeted depletion of a synthetic strain within a mixed community, we first constructed a donor strain by transforming $S17^{\Delta asd::BFP\text{-}nrsR}$ with $\text{pBBR1\_Kan}^{cc}\text{\_pheS*}^{ref}\text{\_oriT}$. The refactored recipient strain used in these experiments was $C6\Delta3\text{-murE}^{ref}$, which harboured a chloramphenicol resistance marker on a plasmid expressing $tRNA^{Ala}_{CGA}$-$tRNA^{His}_{UGA}$. The donor and refactored recipient strains were spiked into a faecal pellet-derived community and incubated overnight to allow for conjugation as described above (see “Selective horizontal gene transfer *in vitro* with faecal pellet-derived communities”). Following incubation, cells were washed from the filter membranes into 2 mL of PBS. Serial dilutions of the population were spotted onto selective 2xYT agar plates to quantify the population size of (i) all potential recipients (no antibiotics or 2,6-diaminopimelic acid), (ii) all transconjugants (kanamycin), (iii) *p*-Cl-Phe-resistant transconjugants (kanamycin and *p*-Cl-Phe), (iii) refactored transconjugants (chloramphenicol, streptomycin and kanamycin), and (iv) refactored *p*-Cl-Phe-resistant transconjugants (chloramphenicol, streptomycin, kanamycin and *p*-Cl-Phe). Streptomycin was added at 2 mg/mL to eliminate members of the native microbiota with background resistance to chloramphenicol. Since there was also some background kanamycin resistance in the faecal pellet-derived community, colony PCR using primers annealing to the plasmid backbone was used to confirm that, in each replicate, >50% of kanamycin and *p*-Cl-Phe-resistant clones were genuine transconjugants (**Extended Data Fig. 10c**).

#### Bacterial delivery to mice for *in situ* studies

All experiments undertaken in this study were performed with the approval of the LMB Animal Welfare and Ethical Review Body and the UK Home Office. Throughout this study, male C57BL/6 Ola mice aged 8-10 weeks old were used. For streptomycin pre-treatment experiments, a day prior to oral gavage *E. coli* strains were diluted 1:100 from an overnight culture into 500 mL of 2xYT containing the appropriate antibiotic. On the day of gavage, this culture was spun down and washed twice in water before resuspension in 2-4 mL water. Mice were given drinking water containing streptomycin (0.5 g/L) for 24 hours before gavage[23], then returned to regular drinking water. Mice were gavaged with 100 μL of cell suspension, which was also plated in serial dilutions for a precise estimate of the dose in each experiment ($10^{9\text{-}12}$). For antibiotic cocktail pre-treatment experiments, *E. coli* strains were prepared as described above. Mice were given drinking water containing ampicillin (1.0 g/L), neomycin sulphate (1.0 g/L), metronidazole (0.5 g/L), vancomycin (0.5 g/L)[24], and blackcurrant solution (10% v/v), for seven days before gavage, then returned to regular drinking water for 1 day prior to gavage with recipient $\text{C6Δ3-murE}^{\text{ref}}$ cells. Mice were gavaged with 100 μL of cell suspension, which was also plated in serial dilutions for a precise estimate of the dose in each experiment ($10^{9\text{-}12}$). For each experiment, two control mice were additionally gavaged with 100 μL of water.

#### Strain survival analysis *in situ*

For experiments assessing survival of engineered strains *in situ*, strains of interest were transformed with a plasmid conferring chloramphenicol resistance. In MDS42, this was an empty pSC101 vector expressing the *cat* gene. For C6Δ3, this was a pSC101-based plasmid containing the $\text{tRNA}^{\text{Ala}}_{\text{CGA}}$-$\text{tRNA}^{\text{His}}_{\text{UGA}}$ operon in addition to the chloramphenicol resistance cassette. Strains were cultured and delivered to mice by oral gavage at a dose of $10^{10}$ cfu as described above (“Bacterial delivery to mice for *in situ* studies”). For four days after gavage, faecal pellets were collected daily. Pellets were resuspended as described above (see “Isolation of live mouse gut bacteria”) and plated in serial dilutions on 2xYT agar plates containing chloramphenicol to estimate bacterial load per gram of faeces.

#### Selective horizontal gene transfer *in situ*

To deliver conjugative payloads from donor to recipient bacteria *in situ*, we adapted a protocol from Ronda *et al.*[13]. The donor and refactored recipient strains were the same as used in “Selective horizontal gene transfer *in vitro* with faecal pellet-derived communities”. Following seven days of drinking water containing the antibiotic cocktail described in (“Bacterial delivery to mice for *in situ* studies”) and one day of regular drinking water, $10^{10}$ cells of the refactored recipient strain were introduced into mice by oral gavage (**Fig. 6a**). This was followed by oral gavage of $10^{10}$ donor cells two hours later. Faecal pellets were collected 24 hours after the first gavage and resuspended in PBS (see “Isolation of live mouse gut bacteria”). An aliquot of the suspension (~40 μL) was analysed by flow cytometry (see “Flow cytometry and FACS measurements”). The remaining resuspension was spotted and spread in serial dilutions on 2xYT agar supplemented with 2,6-diaminopimelic acid (to quantify total population), or on selective 2xYT agar plates to quantify (i) donor (nourseothricin and DAP), (ii) recipient (no antibiotics or DAP), (iii) refactored recipient (hygromycin and streptomycin), and (iv) refactored transconjugant (chloramphenicol) populations.

#### Flow cytometry and FACS measurements

Populations were sorted and counted using a BigFoot Spectral Cell Sorter (ThermoFisher). Excitation was performed with a 488 nm laser set to 125 mW, emission was detected with a 507/19 bandpass filter. For quantification of the $\text{GFP}^{+}$ population, a negative gate was defined based on faecal-derived communities with no donor strain added (**Extended Data Fig. 9b-j**). For isolation of $\text{GFP}^{+}$ populations, two gates were defined for ‘high-expressing’ and ‘low-expressing’ subsets (**Extended Data Fig. 9b-j**). FACS plots were formatted in FlowJo v11.

#### Metagenomic 16S sequencing

Genomic DNA was extracted using QuickExtract DNA Extraction solution (LGC Biosearch Technologies), according to manufacturer’s recommendations. This was either used directly as input for 16S PCR or diluted 1:10 prior to addition to a PCR reaction. 16S rRNA regions were amplified using RapidTaq (Vazyme) and previously described primers, with a forward primer in the V4 region (5’- GTGYCAGCMGCCGCGGTAA-3’)[25] and a reverse primer in the V7 region (5’ ACGTCRTCCMCNCCTTCCTC-3’)[26]. Sequencing was performed and analysed by Plasmidsaurus using an end-ligation approach to prepare samples for full-length sequencing (Oxford Nanopore, R10.4.1) and *emu* software for taxonomic classification of reads[27] (**Extended Data Figs. 9a, 11c**).
